# MVA-MERS-S vaccination induces an IGHV1-69-enriched memory B cell response targeting multiple neutralizing and non-neutralizing epitopes

**DOI:** 10.64898/2026.12.24.776615

**Authors:** Christoph Kreer, Matthias Zehner, Elizabeth McFadden, Cornelius Rohde, Michael Klüver, Anahita Fathi, Susanne Detmer, Sabrina Clever, Meryem Seda Ercanoglu, Michelle Gellhorn Serra, Marie Wunsch, Artem Ashurov, Matthias Madler, Leon Ullrich, Luqiang Guo, Christian Meyer zu Natrup, Sonja Ohrnberger, Nasim Abdi, Lisa Kottege, Denise Engel, Manuel Koch, BSL4 Animal Facility Team, Jory A. Goldsmith, Henning Gruell, Lutz Gieselmann, Alexandra Kupke, Markus Hoffmann, Stefan Pöhlmann, Felix F. Loeffler, Asisa Volz, Marylyn M. Addo, Jason S. McLellan, Stephan Becker, Florian Klein, Marcel Benz, Gesche Gerresheim, Lennart Kämper, Lars Meier, Pauline Neubecker, Lucie Sauerhering, Jörg Schmidt, Kathleen Voigt, Anke-Dorothee Werner

## Abstract

Middle East respiratory syndrome coronavirus (MERS-CoV) is a zoonotic threat with high case fatality and no approved vaccines or specific therapeutics. Here, we characterized long-term humoral immunity elicited by the MVA-MERS-S vaccine at clonal resolution. We longitudinally profiled spike-reactive IgG memory B cells from five vaccinees at 21–25 and four of them at 29–32 months after priming, recovering 1,079 productive heavy chains and generating 194 recombinant IgG1 monoclonal antibodies. The polyclonal repertoire showed convergent IGHV1-69 enrichment and clonal persistence. Neutralizing antibodies primarily targeted the receptor-binding domain (RBD), whereas non-neutralizing antibodies predominantly bound S1 outside the RBD. Competitive ELISA distinguished neutralizing and non-neutralizing epitope clusters on the prefusion-stabilized spike. Cryo-EM revealed divergent binding modes among IGHV1-69 antibodies, including receptor-blocking RBD recognition and binding to a cryptic non-neutralizing epitope in the N-terminal domain. Selected vaccine-induced antibodies conferred prophylactic protection in two mouse models expressing human DPP4, supporting their potential as antibody-based countermeasures.

## INTRODUCTION

Middle East respiratory syndrome coronavirus (MERS-CoV) was first identified in 2012 in a patient from Saudi Arabia presenting with severe respiratory illness and subsequent renal failure.^1^ MERS-CoV belongs to the *Merbecovirus* subgenus (formerly known as betacoronavirus lineage 2C) within the *Betacoronavirus* genus and is closely related to bat coronaviruses, suggesting a possible bat origin.^2^ Dromedary camels have been identified as the primary reservoir, with endemic circulation across the Arabian Peninsula and East Africa.^3,4^ MERS-CoV continues to circulate in camel populations,^5^ posing an ongoing risk for viral diversification and transmission to humans. While most human infections are linked to direct or indirect contact with infected camels,^6^ human-to-human transmission has also been documented,^7^ particularly in healthcare workers.^8^ MERS-CoV infections exhibit significant clinical variability, spanning from asymptomatic cases to severe, often fatal, respiratory illnesses.^9,10^ As of November 2026, 2,646 laboratory-confirmed cases have been reported in 27 countries, predominantly in Saudi Arabia, resulting in 966 deaths (case fatality ratio ∼36.5%).^11^ Due to its continued circulation in animal reservoirs, its zoonotic potential, and its high case fatality rate, MERS-CoV is classified by the World Health Organization as a priority pathogen for research and development in public health emergency contexts.^12^

Entry of MERS-CoV into host cells is mediated by the viral spike (S) glycoprotein, an envelope-anchored, trimeric class I fusion protein that represents the main determinant of viral tropism and the principal target of neutralizing antibodies.^13–15^ The S protein is functionally divided into an N-terminal S1 subunit, which mediates target cell binding, and a C-terminal S2 subunit, which drives membrane fusion upon activation.^16^ Receptor engagement is mediated by the receptor-binding domain (RBD) within S1, which directly interacts with its cellular receptor dipeptidyl peptidase-4 (DPP4, also known as CD26).^13,17^ Consistent with this entry mechanism, several of the most potent MERS-CoV neutralizing monoclonal antibodies (mAbs) described to date target the RBD and neutralize infection by directly competing with DPP4 or sterically blocking receptor engagement.^18–23^ Antibodies directed against other regions of the spike protein, including non-RBD regions of S1 or the S2 subunit, have also been identified but often display distinct functional properties.^19^

In a study of 37 MERS-CoV–infected adults, neutralizing antibodies were detected in all surviving patients but in only approximately half of fatal cases, although the authors noted that neutralizing antibody development was not followed by a rapid clearance of viral RNA from lower respiratory tract tissues.^24^ Nonetheless, treatment of DPP4-transgenic mice with plasma from recovered MERS patients that potently neutralized MERS-CoV in vitro significantly reduced viral loads and improved survival following lethal MERS-CoV challenge.^25^ Moreover, pretreatment with neutralizing mAbs has been shown to prevent MERS-CoV infection in several animal models.^20,26–28^ Together, these findings underscore the importance of inducing potent neutralizing antibody responses for protective immunity against MERS-CoV.

Despite the significant threat posed by MERS-CoV, there are currently no approved vaccines or specific antiviral treatments, including mAbs. Considerable research efforts have focused on the development of effective vaccine candidates,^29–31^ including a modified vaccinia virus Ankara (MVA)-based MERS-CoV spike vaccine, which has demonstrated favorable safety and immunogenicity profiles in clinical trials.^31^ Longitudinal studies have not only demonstrated the MVA-MERS-S-dependent induction of MERS-CoV neutralizing serum antibodies, but have also begun to characterize the persistence and antigenic distribution of MERS-CoV spike-reactive memory B and T cells following vaccination.^32,33^ However, the single-cell organization of these responses remains poorly resolved, particularly how clonal architectures relate to epitope specificity, neutralization mechanisms, and protective activity.

Here, we performed longitudinal single-cell profiling of MERS-CoV S–reactive IgG memory B cells from individuals who previously participated in an MVA-MERS-S vaccination trial,^31,32^ and conducted detailed functional analyses of their encoded B cell receptors. By integrating epitope mapping, structural analyses, and mouse experiments, we connect MERS-CoV S-reactive memory B cell repertoire features to mechanisms of neutralization and in vivo protection and describe potent mAbs with potential for preventive and therapeutic applications against MERS-CoV.

## RESULTS

### MVA-MERS-S elicits a polyclonal memory B cell response dominated by IGHV1-69

Five participants from the MVA-MERS-S clinical trial NCT03615911 who had received either a low (n = 2) or high (n = 3) vaccine dose^31^ were resampled approximately 21– 25 months (t1) and 29–32 months (t2) after their first vaccination (**Figure 1A, Table S1**). Plasma IgG binding to prefusion-stabilized MERS-CoV S protein (S-2P) and MERS-CoV S pseudovirus neutralization were detected at both sampling time points in all participants except for the low-dose, non-boosted vaccinee B (**Figure 1B and C**, **Figure S1A and B**).

**Figure 1.**
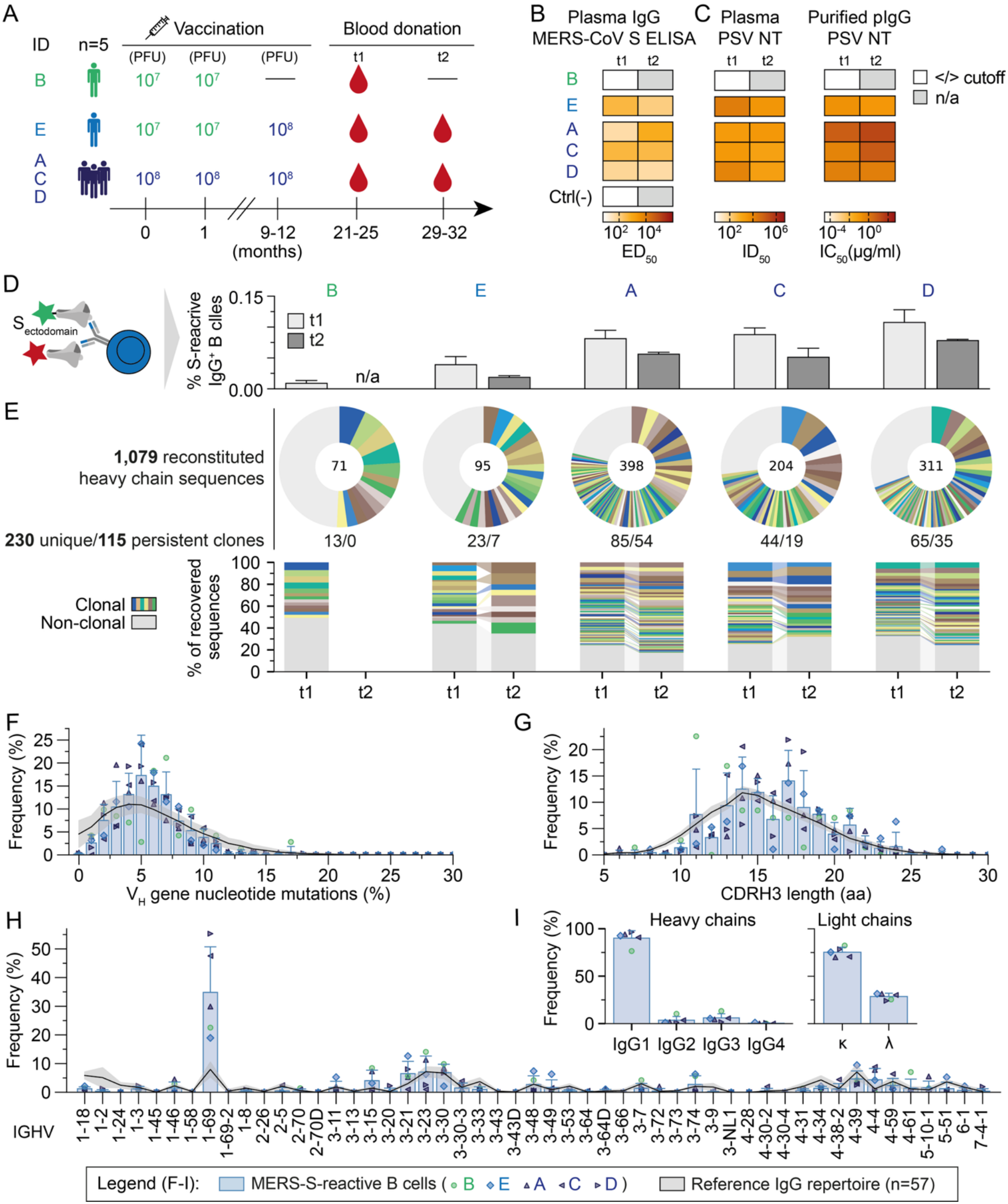
MVA-MERS-S induces durable plasma activity and a clonally persistent IGHV1-69–enriched memory B cell response. (A) Study design and sampling scheme. Five MVA-MERS-S vaccinees received two doses of MVA-MERS-S at 10^7^ or 10^8^ plaque-forming units (PFU), as indicated with an optional boost approximately 9–12 moths after the first vaccination in four participants. Peripheral blood was collected at two time points, 21–25 months (t1) and 29–32 months (t2) after prime vaccination. (B) Plasma IgG binding to prefusion MERS-CoV spike (MERS-CoV S) measured by ELISA at t1 and t2. Heatmap indicates half-maximal effective dilution (ED_50_). Plasma from an unvaccinated blood donor was used as a negative control (Ctrl(-)). (C) Half-maximal inhibitory dilution (ID_50_) for plasma neutralization of MERS-CoV S pseudovirus (Plasma PSV NT) at t1 and t2, and half-maximal inhibitory concentration (IC_50_, µg/mL) for purified plasma IgG neutralization of MERS-CoV S pseudovirus (Purified pIgG PSV NT) at t1 and t2. “</> cutoff” corresponds to the assay limits (lowest plasma dilution or highest IgG concentration tested). (D) Frequencies of MERS-CoV S–reactive IgG+ memory B cells among total IgG+ B cells at t1 and t2, determined by flow cytometric staining with soluble MERS-CoV S ectodomain. Bars show mean ± SD of technical replicates. (E) Clonal composition of recovered MERS-CoV S–reactive heavy chain sequences. Donut plots summarize the number of productive heavy chains per donor (center) and the number of unique or persistent clones over time, where “clones” refer to expanded lineages comprising at least two related sequences (numbers below the donut plots). Stacked bar plots depict the fraction of clonally expanded (colored) versus non-clonal (gray) sequences at t1 and t2. (**F–I**) Sequence features and heavy chain V gene segment usage of MERS-CoV S–reactive B cell receptors. Distributions of heavy chain variable region (V_H_) nucleotide mutation frequency (F), length of the heavy chain complementarity-determining region 3 (CDRH3; G), and IGHV gene segment usage (H) are shown for all recovered sequences across donors, Panel (I) summarizes heavy chain isotype usage and light chain usage (κ versus λ) among recovered paired sequences. An unbiased whole memory IgG reference repertoire of 57 blood donors^34^ is overlaid in all plots (gray). Bars in F–I show mean ± SD over the five donors, which are represented by individual symbols. See also Figure S1 and Table S1. Abbreviations: ID, identifier; n/a, not available.

To characterize the MERS-CoV S antibody memory response at a monoclonal level, we isolated CD20⁺IgG⁺MERS-CoV S-2P-reactive single B cells from all individuals and recovered paired B cell receptor (BCR) heavy and light chain sequences (**Figure S1C**). Frequencies of S-reactive B cells ranged from 0.01% to 0.11% among IgG^+^ cells, were highest at t1 in the high-dose vaccine recipients (A, C, and D), and consistently decreased at t2 in the four participants with paired samples (**Figure 1D**). In total, we sorted 1,340 single B cells and recovered 1,079 productive heavy chains (755 from t1 and 324 from t2) by single-cell RT-PCR (**Figure 1E**). Clustering of heavy chain sequences by V and J gene segment usage and CDRH3 similarity within each individual revealed a polyclonal antibody response with 50–78% clonally related sequences (769 sequences in total), distributed over 13–85 unique expanded lineages (230 in total, **Figure 1E**). The clonal composition between the two time points showed 30–63% persistent clones (115 in total, **Figure 1E**). CDR3 length distributions and mutational loads were similar to reference memory IgG repertoires^34^ with the latter being comparable between the two sampling time points across isolated B cells as well as within persistent clones stratified by donor (**Figure 1F,G, Figure S1D and E**). In contrast to the reference repertoire, MERS-CoV S-reactive B cell receptors were highly enriched for heavy chain variable region (V_H_) gene segments IGHV1-69 (19–55% per individual, mean = 35%), as well as for light chain variable region (V_L_) gene segments IGKV3-20 and IGLV1-51 (**Figure 1H, Figure S1F**). The majority of isolated heavy chains belonged to the IgG1 subclass (90% on average) and preferentially paired with kappa light chains (75% on average among the 824 recovered light chain profiles, including 3% with both productive kappa and lambda light chain sequences; **Figure 1I**). Together, these repertoire features suggest convergent, IGHV1-69-biased clonal selection shaping a persistent MERS-CoV S-reactive B cell memory compartment.

### MERS-CoV S–reactive memory B cells encode potent neutralizing monoclonal antibodies

We cloned and recombinantly expressed a random selection of 194 IgG1 mAbs from MERS-CoV S–reactive memory B cells (22–67 per individual), covering 167 antibodies from expanded B cell clones (116 unique clones) and 27 antibodies from non-expanded B cells. Binding to monomeric and/or prefusion-stabilized trimeric MERS-CoV S was confirmed for 177 of the 194 mAbs (91%, with 15–65 mAbs per individual; **Figure 2A, Table S2**). Next, we quantified neutralization of MERS-CoV S pseudovirus using DPP4-expressing HEK293T cells as a target. Of the 177 S-binding mAbs, 90 (51%) reached 50% neutralization (half maximal inhibitory concentration, IC_50_) at or below 100 µg/mL in at least two independent experiments, with 30 antibodies staying below 95% neutralization due to IC_50_ values close to 100 µg/mL (“incomplete”) or due to reaching a plateau between >50 and ≤95% (“plateau”; **Figure 2B**). Benchmarking against published MERS-CoV neutralizing mAbs revealed that antibodies with comparable or superior potency could be isolated from each vaccinee (**Figure 2C**, **Table S2**). An authentic MERS-CoV (EMC/2012) neutralization assay, which determines the lowest tested antibody concentration that completely prevents cytopathic effects (IC_100_), confirmed that 50 of 177 S-binding mAbs (28%) prevented cytopathic effects at concentrations ≤ 100 µg/mL (**Figure 2D, Table S2**). In an exploratory single-concentration (100 µg/mL) screen of 66 randomly selected S-binding mAbs against pseudoviruses expressing spike proteins from animal-derived merbecoviruses, we observed partial cross-neutralization of closely related dromedary-derived MERS-CoV isolates as well as the more distantly related African bat-derived NeoCoV but not of the Asian bat-derived HKU4 (**Figure S2**).

**Figure 2.**
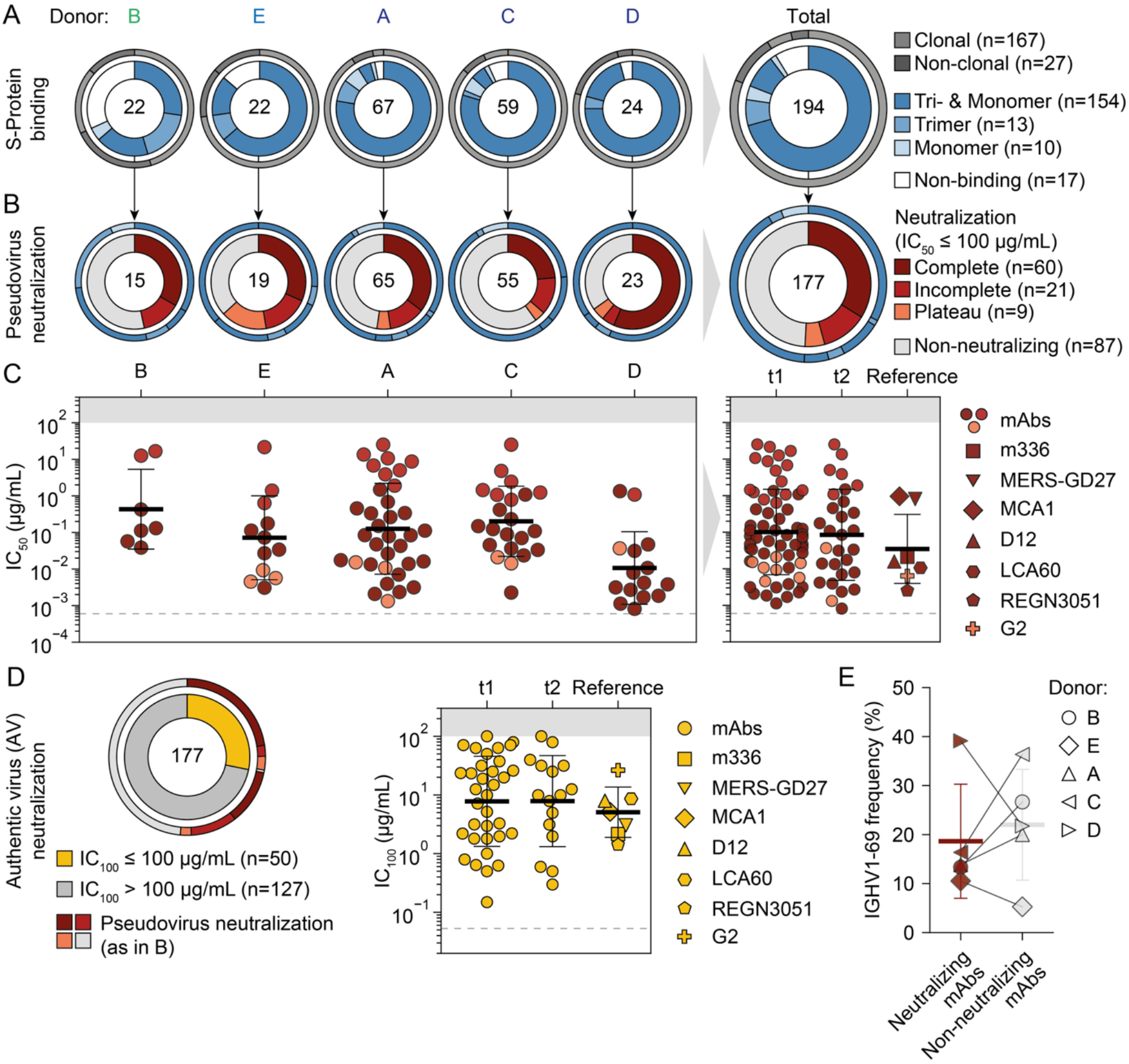
MVA-MERS-S vaccination induces monoclonal antibodies that potently pseudovirus and authentic virus. (A) Overview of monoclonal antibodies (mAbs) cloned and recombinantly expressed from MERS-CoV S–reactive memory B cells per vaccinee. Numbers of expressed mAbs per individual are depicted within the charts. Outer pie charts represent the fraction of clonally expanded versus non-expanded antibodies (color-coded in light and dark gray) and inner pie charts represent the fraction of antibodies with confirmed binding to prefusion-stabilized MERS-CoV S (monomeric and/or trimeric, color-coded in shades of blue). The right pie chart summarizes total numbers across all vaccinees. (B) Pseudovirus neutralization activity among MERS S-binding mAbs per individual and in total. Numbers of binding mAbs are depicted within the pie charts. Outer pie charts depict binding specificities as in (A). mAbs were classified as neutralizing (half-maximal inhibitory concentration [IC_50_] ≤ 100 µg/mL) or non-neutralizing (IC_50_ > 100 µg/mL) with neutralizing mAbs being further divided into the subgroups “complete” (≥ 95% neutralization within the tested range), “incomplete” (50–95% neutralization and IC_50_ values close to 100 µg/mL), or “plateau” (50–95% neutralization with a distinctive plateau and IC_50_ values < 100 µg/mL). (C) Pseudovirus neutralization potencies (IC_50_) of vaccine-elicited neutralizing mAbs grouped by donor (left) and by sampling time point (t1 and t2; right). Published reference neutralizing antibodies are shown for comparison. Each dot represents one mAb; horizontal bars indicate geometric means with geometric SD. The dashed line indicates the lowest tested concentration as the assay cutoff. Color coding represents “complete”, “incomplete”, and “plateau” subgroups as in (B). (D) Authentic MERS-CoV (EMC/2012) neutralization of vaccine-elicited mAbs. The inner pie chart (left) shows the fraction of MERS-CoV S–binding mAbs preventing cytopathic effect at ≤100 µg/mL (IC_100_). The outer pie chart represents the corresponding pseudovirus neutralization as in (B). The scatter plot (right) shows IC_100_ values for authentic virus-neutralizing mAbs grouped by sampling time point (t1 and t2) alongside reference antibodies. Each dot represents one mAb; horizontal bars indicate geometric means with geometric SD. The dashed line indicates the lowest tested concentration as the assay cutoff. (E) Frequency of IGHV1-69 usage among pseudovirus-neutralizing mAbs (including “complete”, “incomplete”, and “plateau” subgroups) and non-neutralizing mAbs for each individual vaccinee. Symbols denote individual donors. See also Figures S2–S4 and Table S2.

Stratifying antibody sequence features by pseudovirus neutralization revealed that neutralizing antibodies had significantly longer heavy chain CDR3s than non-neutralizing antibodies (median 18 residues [Q1–Q3: 15-20] versus median 15 residues [Q1–Q3: 14-17]; common language effect size (CLES) = 0.674; Holm-adjusted *p* = 0.023; **Figure S3A**). The direction of this difference was consistent across all five individuals (CLES, 0.58–0.76; **Figure S3B**) and remained unchanged after collapsing clonally related antibodies within neutralization groups (CLES, 0.53–0.74; data not shown). Although IGHV1-69 was highly enriched among MERS-CoV S–reactive BCRs, it was not predictive of neutralization, as it was prevalent in both neutralizing and non-neutralizing mAbs (**Figure 2E**, **Figure S4**). Non-neutralizing IGHV1-69 antibodies, however, paired almost exclusively with the overall enriched IGKV3-20, whereas the overall enriched IGLV1-51 was more frequent among neutralizing antibodies and did not pair with IGHV1-69 (**Figure S4**).

### MVA-MERS-S induces RBD-focused neutralizing and S1-non-RBD-focused non-neutralizing antibodies

To define the antigenic basis underlying the functional differences, we next characterized the epitope specificities of neutralizing and non-neutralizing antibodies. Subunit ELISAs using recombinant monomeric MERS-CoV S1, RBD, or trimeric S2 proteins revealed a predominance of S1 reactivity (86.4% of 177 S-binding mAbs). Neutralizing antibodies primarily targeted the RBD, whereas non-neutralizing antibodies predominantly recognized S1 outside the RBD (**Figure 3A, Table S2**). A minor fraction of antibodies bound S2 (10.2%), and 3.4% could not be assigned to a single subunit (“unresolved”; **Figure 3A**), consistent with overlapping epitopes not captured by isolated subunits as well as nonspecific or cryptic epitope binding on non-target subunits.

**Figure 3.**
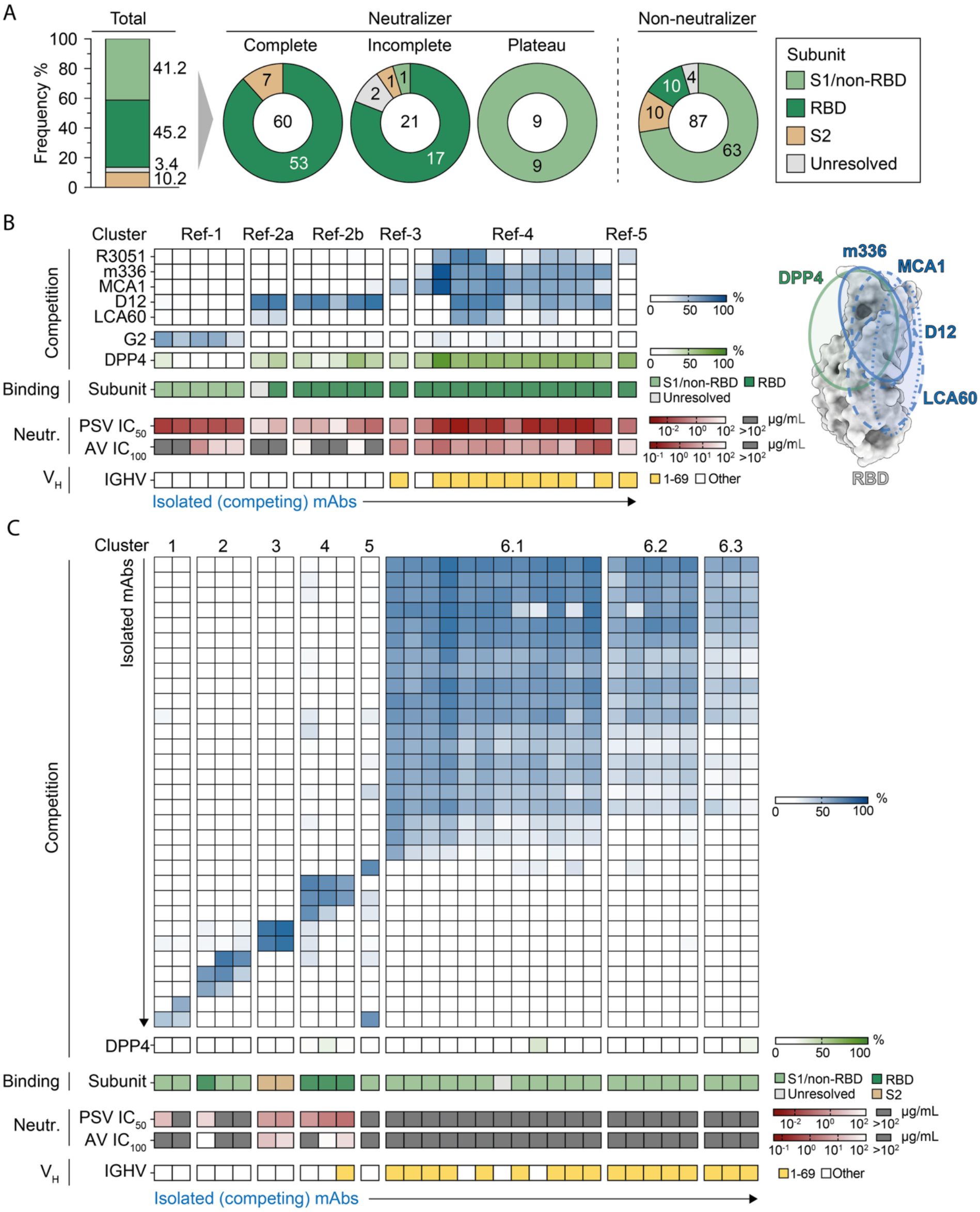
MVA-MERS-S induces predominantly RBD-directed neutralizing antibodies and S1-non-RBD–directed non-neutralizing antibodies. (A) Subunit binding specificities of MERS-CoV S–reactive monoclonal antibodies (mAbs) as determined by ELISA against monomeric MERS-CoV S1 subunit, monomeric receptor-binding domain (RBD), and trimeric S2 subunits. Bars show the overall distribution across all mAbs, donut charts depict the distribution among complete, incomplete and plateau-reaching pseudovirus neutralizers as well as non-neutralizers. “Unresolved” denotes antibodies that could not be assigned to a single subunit. (B) Competition mapping of vaccine-elicited mAbs against five published RBD-reactive reference antibodies, REGN3051 (R3051), m336, MCA1, D12, and LCA60, the N-terminal domain (NTD)-reactive antibody G2 and against soluble DPP4. For DPP4, antibodies were pre-incubated with biotinylated monomeric spike protein and spike binding was detected on DPP4-coated plates. Heatmaps show percent competition relative to binding in the absence of competitor (mean values of n = 2 independent replicates). Vaccine-elicited antibodies were grouped into five reference-defined competition clusters (Ref-1 to Ref-5) based on overlap with reference antibodies. Binding reactivity to S1, RBD, and S2, neutralization activity in pseudovirus (PSV) and authentic virus (AV) assays, and IGHV1-69 usage are overlaid below each cluster. Approximate binding regions of antibodies m336, MCA1, D12, LCA60 and the DPP4 receptor on the MERS-CoV S-RBD are indicated on the right (based on available structural data; see Figure S6 for detailed buried surface areas). (C) Pairwise competition mapping of antibodies with little or no competition with the reference panel. Global clustering of competition profiles resolved these antibodies into six additional competition groups (Clusters 1–6, including subclusters 6.1–6.3). Heatmaps show competition among vaccine-elicited antibodies (mean of n = 2 independent replicates) and competition with DPP4. Subunit binding, neutralization metrics, and IGHV1-69 usage are shown below. Color scales indicate percent competition, EC_50_ binding values, and neutralization potency (IC_50_/IC_100_), as indicated. For (B) and (C), EC_50_ values are from subunit ELISAs in (A), and neutralization (IC_50_/IC_100_) values from Figure 2. See also Figures S5 and S6, and Table S2.

To assess whether vaccine-elicited antibodies recognized linear spike epitopes, we performed peptide array mapping on a subset of 61 antibodies. With the exception of a single RBD-directed antibody recognizing a linear peptide, linear epitope binding was restricted to seven S2-reactive antibodies targeting a previously described C-terminal peptide within residues 1221–1247^32^ (**Figure S5A**). Among all tested S2-reactive antibodies, these peptide-binding antibodies were also the main subset that showed moderate cross-binding to SARS-CoV-2 S protein (**Figure S5B**), consistent with prior reports of conservation in this region across betacoronaviruses.^35^ For the majority of the tested antibodies (53 of 61), however, no peptide binding was detected.

To resolve antigenic relationships at higher resolution, we performed competitive ELISAs on 56 representative mAbs together with six reference antibodies (REGN3051,^21^ D12,^19^ m336,^18^ MCA1,^22^ LCA60,^20^ and G2^19^) using soluble prefusion-stabilized MERS-CoV S-2P as antigen (**Figure 3B**). Structural data for five of the six reference antibodies (all except REGN3051) as well as for DPP4 were publicly available and their buried surface areas on the RBD and NTD are visualized in **Figure S6** as a reference for the competition mapping. Based on competition with reference antibodies, 25 mAbs could be assigned to five reference-defined competition groups (named Ref-1–Ref-5; **Figure 3B**), whereas the remaining 31 antibodies with little or no reference competition were further resolved into six additional groups upon global clustering of pairwise competition profiles (**Figure 3C**). We also assessed competition with DPP4 to annotate receptor-blocking activity, and overlaid neutralization and binding metrics from the assays described above onto the heatmaps for context (**Figure 3B and C**). Among the reference-competing antibodies, we identified one major cluster of RBD-binding antibodies that potently neutralize both pseudovirus and authentic virus, compete with DPP4, and cluster around the strongly overlapping epitopes of MCA1 and m336 (Ref-4; **Figure 3B**, **Figure S6**). Reference clusters 2a and 2b showed competition mainly with D12 and partially with LCA60 (Ref-2a), together with weak DPP4 competition and modest pseudovirus neutralization but almost no authentic virus neutralization (**Figure 3B**). Five S1-non-RBD-reactive antibodies competed with the N-terminal domain (NTD)-targeting reference antibody G2 (Ref-1, **Figure 3B**). This cluster (including G2) is characterized by a plateau phase in pseudovirus neutralization (**Table S2**), with three antibodies also neutralizing authentic virus (**Figure 3B**). The remaining non-reference-competing antibodies mainly target the S1 subunit outside the RBD and lack DPP4 competition, with the majority grouping into the dominant non-neutralizing cluster 6 (consisting of subclusters 6.1, 6.2, and 6.3; **Figure 3C**). Clusters 1 and 2 are functionally less defined, while cluster 4 comprises RBD-reactive and pseudovirus-neutralizing antibodies. Cluster 3 consists of two S2-reactive antibodies that potently neutralized both pseudovirus and authentic virus (**Figure 3C**), and were also reactive to the S2-derived peptide in the peptide mapping experiment (**Figure S5B**, **Table S2**).

Notably, annotation of competition-defined clusters with V_H_ gene segment usage revealed that the predominant IGHV1-69 antibodies segregated into distinct epitope groups. Non-neutralizing IGHV1-69 antibodies predominantly populated the large S1-non-RBD cluster 6, whereas neutralizing IGHV1-69 antibodies were found in reference antibody-competing clusters Ref-3, Ref-4, Ref-5 (**Figure 3B**), as well as the non-reference-overlapping RBD-reactive cluster 4 (**Figure 3C**). This distribution indicates that the frequent recruitment of IGHV1-69 is based on different epitopes that give rise to functionally diverse antibody specificities rather than a single dominant mode of recognition.

### IGHV1-69 facilitates multiple mechanisms to recognize both neutralizing and cryptic non-neutralizing epitopes

To define the molecular basis underlying the functional and epitope diversity of IGHV1-69 antibodies, we selected four antibodies encoded by IGH1-69, including three MERS-CoV-neutralizers (A1-1F12, C1-2E11, E1-1A03) and one non-neutralizing antibody (C1-2B07) for structural analyses (**Figure 4**, **Figures S7–S10**, and **Table S2**). The three MERS-CoV-neutralizing antibodies belong to the RBD-reactive reference cluster Ref-4 (A1-1F12 and E1-1A03; **Figure 3B**) as well as the non-reference-competing cluster 4 (C1-2E11; **Figure 3C**), while the non-neutralizing antibody belongs to the non-reference competing cluster 6.1 and targets the S1 subdomain outside the RBD (C1-2B07; **Figure 3C**). Prior to initiating cryogenic electron microscopy (cryo-EM) studies, we characterized binding kinetics. All four IGHV1-69 antibodies bound MERS-CoV S RBD or the prefusion-stabilized MERS-CoV S-2P trimeric spike ectodomain^36^ with nanomolar to subnanomolar affinities (0.2–2.3 nM) as measured by surface plasmon resonance (SPR; **Figure 4**). C1-2E11 had the slowest calculated dissociation rate constant (*k_d_*=8.2 x 10^-5^ s^-1^), whereas E1-1A03 had the fastest association rate constant (*k_a_*=1.3 x 10^6^ M^-1^s^-1^; **Figure 4B and C**) A1-1F12 exhibited the weakest affinity (*K_D_*=2.3 nM), consistent with a combination of slower association relative to E1-1A03 and faster dissociation relative to C1-2E11 (**Figure 4A–C**).

**Figure 4.**
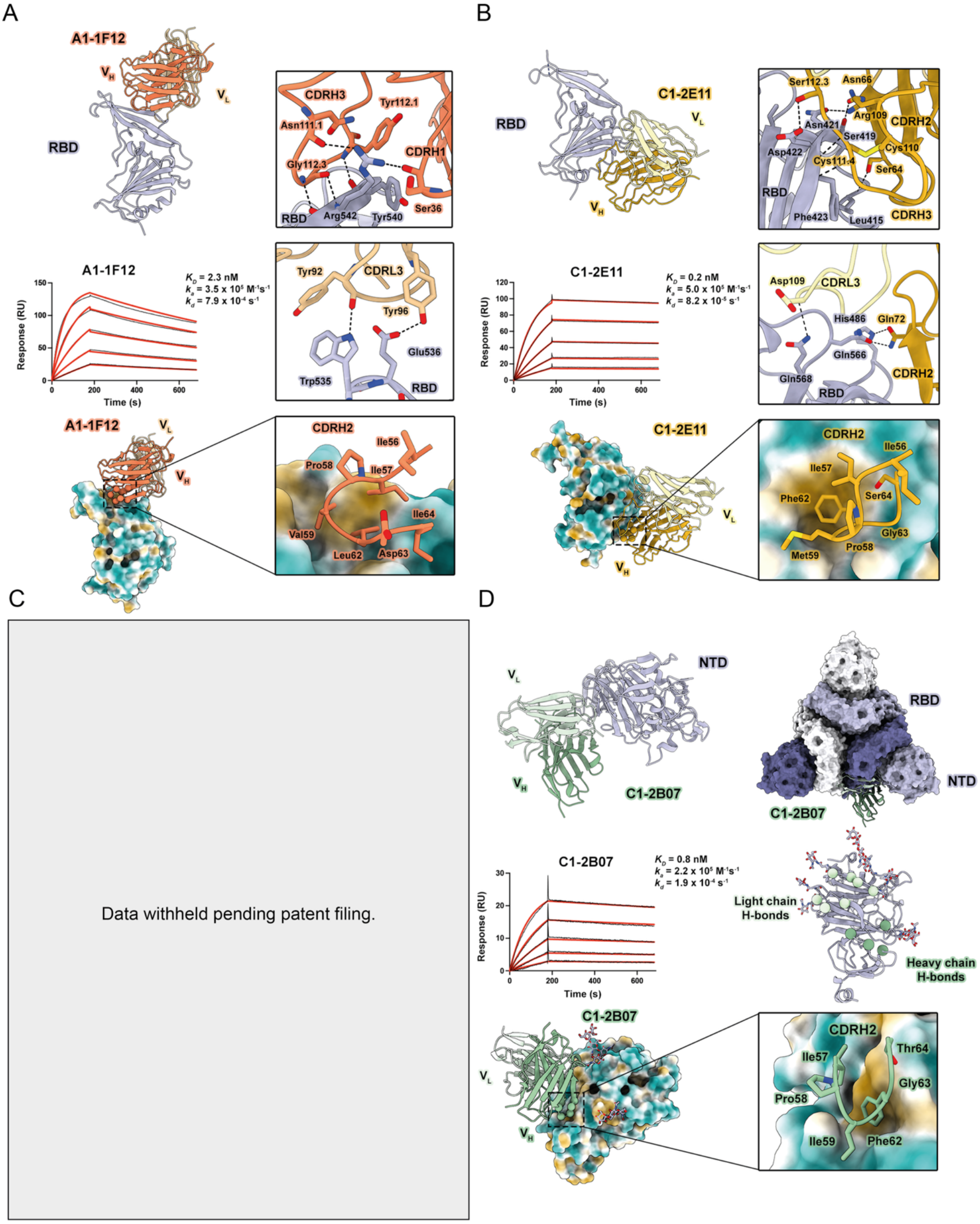
Structural basis of IGHV1-69–mediated recognition of neutralizing and non-neutralizing MERS-CoV spike epitopes. (**A–D**) Cryo-EM structures and SPR binding kinetics of four representative IGHV1-69 antibodies A1-1F12 (A), C1-2E11 (B), E1-1A03 (C), and C1-2B07 (D) in complex with MERS-CoV spike or S1. For each antibody, an overview of the Fab–antigen complex is shown together with representative SPR sensorgrams of Fab–antigen binding at various concentrations ranging from 12-5–200 nM Fab in a twofold dilution series. Insets show key Fab–antigen interface interactions. Surface representations in the bottom-left corner of each panel are colored by hydrophobicity. Oxygen atoms are shown in red, nitrogen atoms are shown in blue, and sulfur atoms are shown in yellow. Hydrogen bonds are shown as dashed lines. For all antibodies, kinetic parameters (*K_D_*, *k_a_*, *k_d_*) derived from SPR are shown next to the sensorgrams. SPR was conducted with immobilized RBD for the RBD-targeting antibodies and MERS-CoV S-2P for the NTD-targeting antibody. Numbering of residues was done according to the IMGT numbering scheme. See also Figures S7–S11 and Tables S2 and S3.

For cryo-EM studies, the prefusion S-2P spike protein was incubated with each Fab (1:3.3 molar ratio) for 15–30 minutes at room temperature before application to and plunge freezing of the EM grids. For all antibodies tested, initial datasets yielded only apo prefusion spikes or disassembled spike debris. We hypothesized that the RBD-binding antibodies induced S1 shedding or premature transition to the postfusion state via receptor mimicry, as previously described.^37^ To capture prefusion antibody-bound states, S-2P was incubated with Fab for 5, 90, 180, or 300 s prior to freezing. Using this approach, we successfully prepared grids suitable for data collection. However, for E1-1A03, even brief incubation (5 seconds) resulted in disassembled spikes, consistent with its rapid on-rate (*k_a_*=1.3 x 10^6^ M^-1^s^-1^). Reducing the S-2P:Fab molar ratio to 1:1.5 enabled successful grid preparation of E1-1A03-bound prefusion S-2P.

The rapid dissociation of the spike proteins by these Fabs suggests that part of their neutralizing potency may stem from their ability to prematurely trigger shedding of the S1 subunit, rendering the spikes inactive on the virion.

A global reconstruction of the A1-1F12–S-2P complex at 2.7 Å resolution revealed two RBDs in the ‘up’ conformation and one RBD in an intermediate state, with a Fab bound to each RBD (**Figure S7A** and **B**). Due to the mobility of the RBDs, the local resolution of the Fab–RBD interface was notably lower and local refinement was performed, resulting in a 3.0 Å resolution local reconstruction (**Table S3** and **Figure S7B**). A1-1F12 targets the receptor-binding motif (RBM, residues 484–567) and the interface comprises seven hydrogen bonds, primarily involving mainchain-to-sidechain contacts (**Figure 4A**, upper and middle close-up views and **Figure S7C**). A1-1F12 buries 936 Å² of surface area on the RBD. Hydrophobic residues encoded in CDRH2 (Ile57, Val59, Leu62) insert into a shallow RBM pocket (**Figure 4A**, lower close-up view and **Figure S7C**). A1-1F12 directly contacts residues involved in DPP4 engagement, including Tyr540 and Arg542 (**Figure 4A**, upper close-up view and **Figure S7C**), consistent with receptor blockade as an additional mechanism of neutralization.

A 3.3 Å resolution global reconstruction of the C1-2E11–S-2P complex showed two RBDs in the up conformation and one RBD in the down conformation, with Fab bound to all three (**Figure S8A**). Local refinement yielded a 3.5 Å resolution map of the Fab–RBD interface (**Figure S8A** and **B**). C1-2E11 recognizes a non-RBM epitope and can bind both RBD-up and RBD-down conformations (**Figure 4B**). The interface is stabilized by nine hydrogen bonds and buries 878 Å² of RBD surface area, with hydrophobic contributions from CDRH2 residues Met59 and Phe62 (**Figure 4B** and **Figure S8C**). C1-2E11 does not directly contact DPP4-interacting residues, and structural superposition with an RBD–DPP4 complex (PDB ID: 4L72)^17^ reveals limited steric overlap (**Figure S8D**), consistent with its weak DPP4 competition profile (antibody 3 in the non-reference competing cluster 4, **Figure 3C**). These data suggest that receptor blockade may only partially contribute to the neutralization activity of C1-2E11, while its primary mechanism is likely premature dissociation and inactivation of spike proteins.

A 3.5 Å resolution global reconstruction of the E1-1A03–S-2P complex revealed all three RBDs in the up conformation with a Fab bound to each (**Figure S9A**). Local refinement yielded a 3.6 Å resolution reconstruction of the Fab–RBD interface (**Figure S9A** and **B**). E1-1A03 binds the RBM exclusively in the RBD-up conformation (**Figure 4C**) and forms an extensive interaction network comprising eleven hydrogen bonds and three salt bridges, largely mediated by the heavy chain (**Figure 4C**, upper and middle close-up views and **Figure S9C**). CDRH2 residues Ile57, Phe59, and Phe62 mediate hydrophobic packing within the RBM, resulting in 931 Å² of buried RBD surface area (**Figure 4C**, lower close-up view and **Figure S9C**). The binding orientation closely mimics that of DPP4, and E1-1A03 contacts multiple residues at the DPP4 interface, including Lys502, Asp510, Arg511, Glu513, Arg542, and Ser557 (**Figure 4C**, upper and middle close-up view and **Figure S9C**). Thus, E1-1A03 acts as a DPP4 mimic by binding to RBDs only in the up conformation and rapidly triggering dissociation and refolding of the spike protein.

In contrast to the RBD-directed neutralizing antibodies, attempts to capture the non-neutralizing S1/non-RBD-binding IGHV1-69 antibody C1-2B07 in complex with prefusion S-2P consistently yielded grids containing only apo prefusion spike, suggesting recognition of a cryptic epitope that is not accessible in the intact trimer. Therefore, we determined a cryo-EM structure of C1-2B07 in complex with a MERS-CoV S1 monomer (**Figure S10A**). To increase the mass of the complex and aid particle alignment, the complex was co-incubated with a nanobody targeting the CH1 domain of the Fab and a secondary “Legobody” Fab that binds to the nanobody.^38^ Refinement of the C1-2B07–S1–nanobody–Legobody complex yielded a 3.5 Å resolution global reconstruction, with local refinement of the Fab–NTD interface reaching 3.3 Å resolution (**Figure S10A** and **B**). The structure revealed that C1-2B07 binds a recessed NTD surface through a light chain–dominated interface, burying 1,082 Å² of NTD surface area and engaging a hydrophobic pocket via IGHV1-69–encoded CDRH2 residues Ile57 and Phe62 (**Figure 4D**, close-up view and **Figure S10C**). Structural superposition with a trimeric spike showed that this epitope is occluded in the context of the intact trimer in both RBD-up and RBD-down conformations (PDB ID: 5X5C,^16^ **Figure 4D**). Despite its high affinity, C1-2B07 is non-neutralizing, consistent with its inaccessible target and inability to interfere with receptor engagement. Of note, this antibody was isolated using a prefusion-stabilized S protein, suggesting that transient shifting of protomers, or possibly larger conformational changes, expose the C1-2B07 epitope, allowing this antibody to bind.^39^

Across all four structures, antigen recognition utilized IGHV1-69–encoded CDRH2 residues that mediated hydrophobic interactions in both neutralizing and non-neutralizing binding modes. Notably, neutralizing antibodies were encoded by both the phenylalanine (Phe, F) and leucine (Leu, L) IGHV1-69 allelic classes at IMGT position 62, indicating that either allele can support the development of neutralizing antibodies. In addition, position 62 was only rarely mutated, which is consistent with a predominantly germline-encoded mode of recognition (**Figure S11A**). While the overall distribution of F and L alleles among MERS-CoV S–reactive IGHV1-69-utilizing antibodies was comparable to that of the whole IgG reference dataset, the F/L-allelic ratio varied substantially between donors (**Figure S11B**).

### Monoclonal antibodies from vaccinated individuals confer protection against MERS-CoV infection in vivo

To determine whether vaccine-elicited mAbs can protect against MERS-CoV infection in vivo, we employed a well-established mouse model in which human DPP4 is expressed via adenoviral transduction (Adeno-DPP4) to make mice susceptible to MERS-CoV infection.^40,41^ As representative antibodies, we selected three different mAbs (C1-2A05, E1-1A03, A2-2G06), each from a different donor, targeting mutually exclusive epitopes (S1/non-RBD, RBD, and S2, respectively), and neutralizing both the pseudovirus and the authentic virus (**Figure 5A**, **Table S2**). Animals received a single prophylactic dose of either an individual antibody or a cocktail of all three antibodies in equal mass proportions (total antibody dose of 40 mg/kg) via intraperitoneal (i.p.) or intranasal (i.n.) administration one day prior to intranasal viral challenge (**Figure 5A**). After four days, mice were euthanized and lungs were analyzed for evidence of viral infection by microscopy, by viral RNA-qPCR, and by infectious virus titers in tissue homogenates. Median lung tissue infection scores showed a modest shift toward lower values in MERS-CoV-neutralizing antibody-treated animals following i.n. administration, whereas only minor differences were observed following i.p. administration, with substantial overlap between treatment and control groups (**Figure 5B**). MERS-CoV–specific qPCR, however, revealed a pronounced reduction in viral RNA loads following antibody administration, with treatment effects varying significantly between administration routes (two-way ANOVA of log_10_-transformed viral RNA loads, treatment × route interaction: F(4,40) = 19.30, p < 0.0001; **Figure 5C**, upper graphs). Following both i.p. and i.n. administration, E1-1A03, A2-2G06, and the antibody cocktail significantly reduced viral RNA loads compared with the control antibody (Šídák-adjusted *p* ≤ 0.0005), whereas the reduction observed with C1-2A05 did not reach statistical significance after adjustment. The antibody cocktail resulted in significantly lower viral RNA loads than C1-2A05 following both routes, whereas no significant differences were detected between the cocktail and either E1-1A03 or A2-2G06. Relative to the controls, viral RNA reductions were more pronounced following i.n. administration of E1-1A03, A2-2G06, and the cocktail. mCherry transcript levels, reflecting Adeno-DPP4 transduction efficiency, were comparable across groups (**Figure 5C**, bottom graphs), suggesting that transduction differences were unlikely to account for the observed effects. Consistent with qPCR findings, infectious virus titers (50% tissue culture infectious dose, TCID_50_) in lung homogenates were below the assay detection limit in all antibody-treated groups, regardless of the administration route, whereas infectious virus remained detectable in all except one control-treated animal (**Figure 5D**).

**Figure 5.**
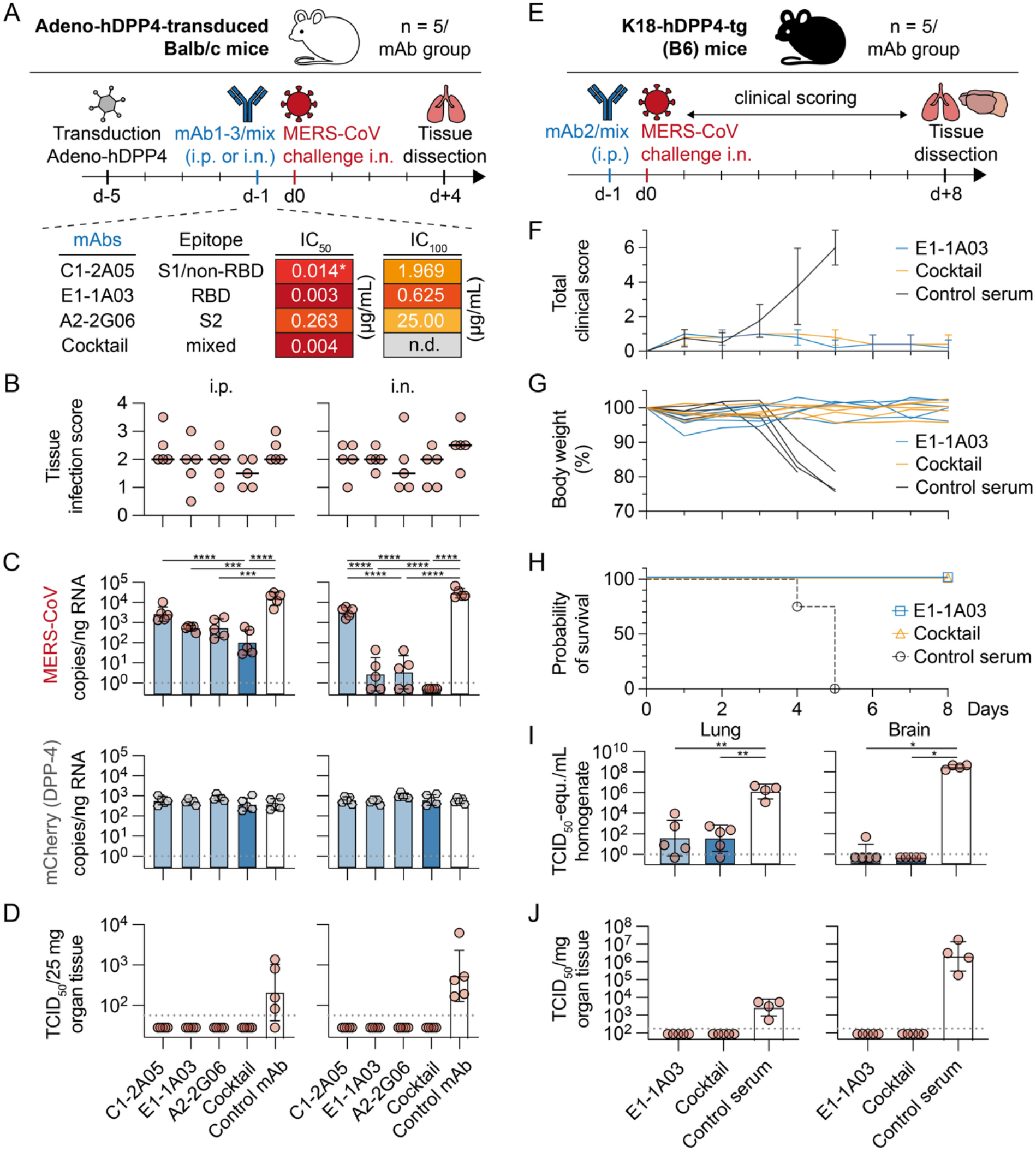
Vaccine-induced monoclonal antibodies confer prophylactic protection against MERS-CoV infection in vivo. (A) Experimental design for prophylactic antibody protection in an Adeno-DPP4 mouse model. Mice were transduced with an adenoviral vector encoding human DPP4 (Adeno-DPP4) at day -5, treated prophylactically at day -1 with a single monoclonal antibody (mAb) or a three-antibody cocktail in equal mass proportions at a total antibody dose of 40 mg/kg via intraperitoneal (i.p.) or intranasal (i.n.) administration, and infected with MERS-CoV at day 0. Lung tissues were collected at day +4 for downstream analyses. The three vaccine-induced antibodies C1-2A05, E1-1A03, and A2-2G06 were used. Absolute IC_50_ values from the pseudovirus neutralization assay and IC_100_ values from the authentic virus neutralization assay are shown for each antibody (derived from Figure 2). (B) Histopathological tissue infection scores in lung sections from MERS-CoV–infected mice following i.p. or i.n. antibody administration. (C) Quantification of MERS-CoV RNA loads in lung homogenates by qPCR (top). mCherry transcript levels (bottom) were used as a control for comparable Adeno-DPP4 transduction efficiency across groups. Statistical analysis of viral RNA loads was performed using ordinary two-way ANOVA on log_10_-transformed values, followed by Šídák’s multiple comparisons test with adjustment across all 20 pairwise comparisons within both administration routes (****p < 0.0001, ***p < 0.001). The lower limit of detection (LLOD = 1) is indicated by the dotted line. Values below LLOD were set to LLOD/2. (D) Infectious virus titers in lung homogenates determined by 50% tissue culture infectious dose (TCID_50_) assay on Vero C1008 cells. Each symbol represents one mouse (n = 5 per group); bars indicate geometric mean and geometric SD. LLOD was 56 (dotted line). Values < LLOD were set to LLOD/2. DZIF-10c, a non-MERS-reactive SARS-CoV-2 antibody, was used as the control in (B-D). (E) Experimental design for prophylactic antibody protection in K18-hDPP4 transgenic mice. Animals received i.p. administration of the RBD-specific mAb E1-1A03, the three-antibody cocktail, or control serum one day before i.n. challenge with MERS-CoV. Animals were monitored daily for clinical signs of disease. Lung and brain tissues were collected from animals that died during the experiment and from surviving animals following scheduled euthanasia on day eight post infection. Each treatment group comprised five mice, and the control group comprised four animals. (F) Disease progression following MERS-CoV challenge, assessed by daily clinical scoring. Data are presented as mean ± SD. (G) Changes in body weight following MERS-CoV challenge, expressed as a percentage of initial body weight. Individual trajectories of antibody-treated animals are colored in blue (E1-1A03) and yellow (cocktail), whereas control animals are colored in black. (H) Kaplan–Meier survival curves of MERS-CoV–challenged mice following prophylactic antibody administration. E1-1A03 and three-antibody antibody cocktail are colored in blue and yellow, respectively, whereas control animals are shown in black. (I) MERS-CoV RNA levels in lung and brain tissues were quantified by qPCR and expressed as TCID₅₀ equivalents relative to free-virus controls. Individual data points represent single animals, bars and error bars indicate geometric mean and geometric SD. Viral RNA loads in lungs were analyzed using ordinary one-way ANOVA on log_10_-transformed values, followed by Tukey’s multiple comparisons test. As viral RNA levels remained below the assay detection limit in all but one antibody-treated brain sample, cerebral viral RNA detection rates (detectable vs. undetectable) were compared using two-sided Fisher’s exact tests with Holm adjustment for the two comparisons against the control group. LLOD is indicated as a dotted line and values below the assay detection limit were set to LLOD/2. Statistical significance is indicated as *p < 0.05, **p < 0.01, and ***p < 0.001. (J) Infectious virus titers in lung and brain homogenates determined by 50% tissue culture infectious dose (TCID_50_) assay on Vero cells. Each symbol represents one mouse (n = 5 per treatment group and n = 4 for the control group); bars indicate geometric mean and geometric SD. LLOD was 1 (dotted line). Values < LLOD were set to LLOD/2. See also Table S2. Abbreviations: RBD, receptor-binding domain; i.p., intraperitoneal; i.n., intranasal.

Based on these results, we tested the RBD-targeting antibody E1-1A03 and the triple cocktail in the lethal K18-hDPP4-tg mouse model, which expresses human DPP4 under the cytokeratin 18 promoter in epithelial cells of the airways, parts of the central nervous system, and other tissues.^42^ Mice received a total antibody dose of 40 mg/kg i.p. administration one day prior to lethal challenge with MERS-CoV and were monitored daily for clinical signs of disease. Lung and brain tissues were collected from mice that died during the experiment and from all surviving mice following scheduled euthanasia on day eight post infection (**Figure 5E**). All control animals receiving serum from MVA-only vaccinated mice showed increased clinical scores accompanied by body weight loss starting at day three post infection (**Figure 5F and G**), and eventually died within the following two days (**Figure 5H**). In contrast, all mice receiving either E1-1A03 or the triple cocktail remained free of clinical signs and survived the experiment (**Figure 5F–H**). Compared with control animals, both antibody treatments significantly reduced MERS-CoV RNA levels by approximately 4.5 log_10_ units in lung tissue (expressed as TCID_50_ equivalents to free virus controls;^43^ one-way ANOVA of log_10_-transformed values, F(2,11) = 16.12, p = 0.0005; Tukey-adjusted *p* ≤ 0.0011; **Figure 5I**). In brain tissue, viral RNA was detectable in only one of five animals receiving the RBD-specific mAb and remained below the detection limit in all five animals receiving the antibody cocktail, compared with four of four control animals (two-sided Fisher’s exact tests, Holm-adjusted *p* = 0.0476 and *p* = 0.0158, respectively; **Figure 5I**). Consistent with these findings, infectious virus titers in lung and brain homogenates remained below the assay detection limit in all antibody-treated animals, whereas infectious virus was detectable in control animals (**Figure 5J**).

Together, these results demonstrate that vaccine-induced mAbs can provide prophylactic protection against MERS-CoV infection in vivo, supporting their potential for antibody-based prevention strategies.

## DISCUSSION

In this study, we provide a clonal-resolution analysis of the long-term human antibody response elicited by MVA-MERS-S vaccination. While previous work has established the development and persistence of MERS-CoV S–specific serum antibodies and memory B cells after vaccination,^32,33^ our data extend these observations by resolving the response at the level of individual clones, monoclonal antibodies, epitope specificities, and high-resolution structures. This integrated approach links germline gene usage, antigenic targeting, neutralization mechanisms, and in vivo protection.

Despite declining frequencies of circulating spike-reactive IgG memory B cells over time, we observed substantial clonal persistence across longitudinal sampling points more than two years after the first vaccination. These findings support the establishment of a durable memory B cell compartment at the clonal level following MVA-MERS-S vaccination, despite the overall contraction of the circulating memory B cell response. Similar patterns of memory B cell persistence have been described after vaccination or infection with other viral pathogens, including influenza virus and SARS-CoV-2.^44–46^

A prominent feature of the vaccine-elicited repertoire was the strong enrichment for IGHV1-69 across donors and sampling time points. IGHV1-69 has previously been identified as a recurrently used germline gene segment in antibody responses to glycoproteins from numerous viruses, such as influenza virus,^47–49^ HIV-1,^50–52^ HCV,^53,54^ and coronaviruses,^55,56^ including MERS-CoV following natural infection.^23^ Our data demonstrate that this enrichment extends to the human MVA-MERS-S vaccine response and is maintained at the clonal level over time. Importantly, IGHV1-69 usage alone was not predictive of neutralizing activity, as both neutralizing and non-neutralizing antibodies frequently utilized this gene segment. Distinct light chain pairing patterns were also observed, with non-neutralizing IGHV1-69 antibodies preferentially pairing with IGKV3-20, whereas neutralizing non-IGHV1-69 antibodies more often utilized alternative light chains, including IGLV1-51.

Epitope mapping revealed a clear association between epitope specificity and neutralizing activity, with neutralizing antibodies predominantly targeting the RBD, whereas non-neutralizing antibodies mainly targeted S1 regions outside the RBD. Peptide mapping further revealed that only a small subset of antibodies exhibited peptide reactivity, mainly directed against a conserved linear S2 C-terminal peptide previously described at the polyclonal level.^32^ Notably, antibodies targeting the same linear S2 epitope have also recently been identified after SARS-CoV-2 vaccination and infection and belong to a public IGHV1-46–encoded antibody class.^35^ The absence of detectable peptide binding for the majority of tested antibodies is consistent with predominant recognition of conformational spike epitopes.

Structural analyses provided a mechanistic explanation for the functional diversification of IGHV1-69 antibodies. RBD-directed IGHV1-69 antibodies targeted different epitopes on the RBD with comparable binding affinities and rapidly destabilized and dissociated the recombinant spike trimers. This may be the primary mechanism of neutralization, as premature spike disassembly could render virions non-infectious prior to attachment. The same phenomenon has been previously observed for antibodies targeting the SARS-CoV spike protein.^37^ Additionally, two of the antibodies directly contacted residues involved in DPP4 engagement, indicating that these antibodies may also mediate neutralization through receptor blockade. In contrast, C1-2E11 bound a non-RBM epitope and showed only weak DPP4 competition, suggesting that receptor blockade contributes only partially to its neutralization activity. Nonclassical neutralization mechanisms, including interference with receptor engagement dynamics or stabilization of non-productive spike conformations, have been described for antibodies targeting SARS-CoV-2 and may also contribute to C1-2E11’s mode of action.^57,58^

The non-neutralizing IGHV1-69 antibody C1-2B07 recognized a cryptic NTD epitope that is occluded in the prefusion spike trimer. The induction of this antibody class may point to the decay of the S protein in the original MVA-MERS-S vaccine, which was based on the unstabilized wild-type S protein.^59^ Controlling the conformational landscape of class I fusion proteins by prefusion stabilization has been shown to improve the induction of potent neutralizing responses and might be an option to decrease the proportion of non-neutralizing NTD antibodies.^36,60,61^ However, further studies will be required to determine whether cryptic-epitope antibodies elicited by MVA-MERS-S vaccination can also contribute to MERS-CoV immunity through alternative antibody functions, such as Fc-mediated activities.

Finally, prophylactic administration of isolated neutralizing mAbs reduced viral RNA and infectious virus titers in the lungs of human DPP4–transduced BALB/c mice and protected K18-hDPP4-tg mice from a lethal MERS-CoV challenge. These findings demonstrate that vaccine-induced antibodies are sufficient to mediate in vivo protection and support further exploration of these mAbs for both prophylactic and therapeutic applications against MERS-CoV.

## ACKNOWLEDGEMENTS

We thank Hanna Janicki, Maike Schlotz, Ricarda Stumpf, Jasmin Heidepriem and Michael Korenkov for excellent technical assistance, the BSL4 team, namely Markus Eickmann, Gotthard Ludwig and Sebastian Schmidt, and all members of the contributing laboratories for continuous support and helpful discussion. This work was funded by grants from the German Center for Infection Research (DZIF to M.W. and F.K.; DZIF grant No. TTU 07.866_00 to M.Z; DZIF grant No. FKZ 80095CLANF to A.F.; DZIF TTU 01.820_00 to A.V.; DZIF TTU Animal Facility grant No. FKZ 8033701718 to A.K. and S.B.; DZIF TTU 01.829 to S.P.), the German Research Foundation (DFG; CRC 1279, to F.K.; CRC 1310, to F.K. and C.K.; DFG ZE 1354/2-1 to M.Z.), Welch Foundation (F-0003-19620604 to J.S.M.), the European Research Council (ERC-StG639961 to F.K.), and the European Union under grant agreement 101202831 (EVH to A.V. and F.K.). Views and opinions expressed are however those of the author(s) only and do not necessarily reflect those of the European Union or HaDEA. Neither the European Union nor the granting authority can be held responsible for them. M.Z. and H.G. are supported by the Else Kröner-Fresenius-Stiftung. The work was supported by funding from the CMMC to C.K. (CAP45) and M.Z. (CAP41, B11).

## AUTHOR CONTRIBUTIONS

Conceptualization, C.K., M.Z., F.K.; Methodology, C.K., M.Z., E.M., C.R., M.G.S., A.K., A.V., J.S.M., S.B., F.K.; Investigation, C.K., M.Z., E.M., C.R., M.K., S.D., S.C., M.S.E., M.G.S., M.W., A.A., M.M., L.U., L.G., C.M.z.N., S.O., N.A., L.K., D.E., M.Ko., BSL4 Animal Facility Team, J.A.G., H.G., L.Gi., A.K., F.F.L.; Formal analysis, C.K., M.Z., E.M., C.R., M.G.S., M.K., S.C., S.D., A.A.; Resources, A.F., M.H., S.P., F.F.L., J.S.M., S.B., F.K.; Data curation: C.K., M.Z., E.M.; Writing – original draft, C.K., E.M.; Writing – review & editing, all authors; Visualization, C.K., M.Z., E.M.; Supervision, F.F.L., A.V., M.M.A., J.S.M., S.B., F.K.; Funding acquisition, C.K., M.Z., A.K., A.V., S.B., J.S.M., F.K.

## DECLARATION OF INTERESTS

C.K., M.Z., H.G., and F.K. have pending patents listed on coronavirus-neutralizing antibodies. A.F. is currently an employee of BioNTech SE. All other authors declare no competing interests.

## DECLARATION OF GENERATIVE AI AND AI-ASSISTED TECHNOLOGIES in the writing process

During the preparation of this work, the authors used ChatGPT (OpenAI) for proofreading, correcting typographical and grammatical errors, and improving the clarity, readability, and linguistic quality of the manuscript. After using this tool, the authors reviewed and edited the content as needed and takes full responsibility for the content of the publication.

## SUPPLEMENTAL INFORMATION

Document S1. Supplemental Figures S1–S11 and Supplemental Tables S1–S3

## METHODS

### RESOURCE AVAILABILITY

#### Lead Contact

Further information and requests for resources and reagents should be directed to and will be fulfilled by the Lead Contact, Florian Klein.

### Materials Availability

Requests for materials will be fulfilled by the Lead Contact and might require a Material Transfer Agreement (MTA) for non-commercial use.

### Data and Code Availability

PDB files of all reported structures and associated EM maps will be made available upon successful peer review.

Data supporting the findings of this study are provided in the article and its supplemental information. Additional underlying data and analysis code are available from the Lead Contact upon request. Access to antibody sequence data is currently subject to restrictions related to ongoing patenting activities. Where applicable, data sharing may require a Data Transfer Agreement.

## EXPERIMENTAL MODEL AND STUDY PARTICIPANT DETAILS

### Enrollment of study participants and study design

Blood samples were collected from donors who previously participated in a clinical MVA-MERS-S vaccine trial (NCT03615911) after providing written informed consent under the separate protocol 16-054, approved by the Institutional Review Board (IRB) of the University Hospital Cologne. All samples were handled according to the safety guidelines of the University Hospital Cologne. Five participants in the MVA-MERS-S clinical trial (NCT03615911) who received either a low (n = 2) or high (n = 3) vaccine dose were resampled approximately 21-25 months (t1) after their first vaccination, and four participants were resampled 29–32 months (t2) after their first vaccination.. Study participants were randomly selected based on sample availability. All participants were female. Additional information on study participants is reported in **Table S1**.

### Cell lines

HEK293-6E (RRID: CVCL_HF20) was used in the production of monoclonal antibodies (mAbs), HEK293T (RRID: CVCL_1926) for generating pseudovirus particles, HEK293T cells expressing the human angiotensin-converting enzyme 2 (HEK293T-hACE2; RRID: CVCL_A7UK) or the human dipeptidyl peptidase-4 (HEK293T-hDPP4; generated in this study) for pseudovirus neutralization assays, HEK293-EBNA (RRID: CVCL_6974) for S protein and DPP4 production for ELISA, and FreeStyle 293-F (RRID: CVCL_D603) to express spike proteins for structural analysis. Unless otherwise indicated, adherent HEK293T cells and derivatives were cultured in DMEM (Gibco) supplemented with 10% FBS, 1% Penicillin/Streptomycin, 1 mM L-glutamine and 1 mM sodium pyruvate. Cells were grown on tissue culture–treated T75 flask or 15 cm dishes (Sarstedt) at 37 °C and 5% CO_2_. HEK293-6E, HEK293-EBNA and FreeStyle 293-F cells were cultured at 37 °C and 6% (HEK293-6E, HEK293-EBNA) or 8% (FreeStyle 293-F) CO_2_ in FreeStyle Expression Medium (Thermo Fisher) and kept under constant shaking at 110–120 rpm. Vero C1008 cells (RRID: CVCL_0574) were used for 50% tissue culture infectious dose (TCID_50_) determination and authentic virus propagation, HuH-7 cells (RRID: CVCL_0336) were used for authentic virus neutralization assays. Both cell lines were cultured as described elsewhere.^62^ Vero cells (ATCC® CCL-81™) were maintained in DMEM (Sigma-Aldrich) with 10% FBS (culturing) / 2% FBS (infection assay) and 100 U/mL penicillin–streptomycin (Gibco) at 37 °C with 5% CO_2_.

### Viruses

For the pseudotyped lentiviral (pseudovirus) system encoding coronavirus spike proteins, spike (S) protein sequences were derived from published reference strains and live virus isolates. MERS-CoV spike was based on MERS-CoV England 1 (NCBI Gene ID: 37616432, GenBank: AFY13307.1). SARS-CoV-2 spike was based on Wu01 (GISAID: EPI_ISL_40671). In addition, spike sequences from camel-derived MERS-CoV isolates (GenBank accession numbers: MERS(Oman_1_2015)-S, AQZ41296.1; MERS(Nigeria/NV1405/2016)-S, AVN89376.1; MERS(Kenya/C1215/2018)-S, AXP07345.1; MERS(Egypt/NRCE-HKU205)-S, AHL18090.1; MERS(Egypt/NRCE-HKU270)-S, QDI73610.1; MERS(Morocco/CIRAD-HKU213/2015)-S, AVN89324.1) and bat-associated merbecoviruses including HKU4 (GenBank: YP_001039953.1) and NeoCoV (GenBank: AGY29650.2) were used. For pseudovirus constructs, C-terminally truncated spike forms were generated to enhance particle incorporation (NeoCoV Δ15; all other spikes Δ13). In the case of HKU4, a human codon-optimized variant was used. Coronavirus-spike proteins were cloned in a pcDNA3.1 vector and pseudovirus was produced as described previously. In brief, plasmids encoding HIV-1 Tat, HIV-1 Gag/Pol, HIV-1 Rev, Firefly luciferase followed by an IRES-ZsGreen, and the corresponding spike construct were co-transfected in HEK293T cells using FuGENE 6 Transfection Reagent (Promega) in Dulbecco’s Modified Eagle Medium (DMEM, Thermo Fisher). Culture supernatant was harvested at 48 h and 72 h post transfection and stored at -80 °C.

For authentic virus neutralization of mAbs and tissue homogenates from human DPP4-transgenic BALB/c mice, MERS-CoV EMC/2012 isolate (GenBank: NC_019843.3) was propagated and titrated in Vero C1008 cells. Next generation sequencing revealed three point mutations that deviate from the consensus sequence: G21.735C, T24.532C, G27.162A. All experiments with MERS-CoV were carried out in the BSL4 laboratory of the Marburg University, Germany. For authentic virus neutralization of tissue homogenates from K18-hDPP4-tg mice, MERS-CoV (isolate EMC-2012) was obtained from Viroscience Department, Erasmus Medical Center Rotterdam and propagated in Vero cells. All experiments and applications with MERS-CoV were performed in BSL-3 laboratories and BSL-3 stables at the Research Center for Emerging Infections and Zoonoses (RIZ), University of Veterinary Medicine Hannover, Germany.

### Animals

Female BALB/c mice (Charles River Laboratories) were kept in groups of five animals in individually ventilated cages (IVCs, Tecniplast). 6 - 8 weeks old animals were assigned to study groups randomly. All performances working with infectious MERS-CoV in stables and laboratories were conducted in BSL-4 facilities at the Institute of Virology, Philipps-Universität Marburg, Marburg, Germany.

Female and male K18-hDPP4-tg mice (B6;SJL-Tg(KRT18-DPP4)3Pbmj/J, JAX Stock #033726) were kept in groups of two to five animals in IVCs (Tecniplast). 8 - 20 weeks old animals were assigned to study groups randomly with equal distribution of sex per group. All performances working with infectious MERS-CoV in stables and laboratories were conducted in BSL-3 facilities at the RIZ, University of Veterinary Medicine, Hanover, Germany.

### Animal study approvals

The BSL-4 MERS-CoV animal experiment with BALB/c mice complied with European (Directive 2010/63/EU) and German regulations and were approved by Regierungspräsidium Gießen (Hesse, Germany, AZ V54 –19 c 20 15 h 01 MR 20/7 Nr. G 68/2023). The BSL-3 MERS-CoV animal experiment with K18-hDPP4-tg mice complied with European (Directive 2010/63/EU) and German regulations and were approved by LAVES (Lower Saxony, Germany, AZ 33.33-42502-04-24-00681).

## METHOD DETAILS

### Cloning and production of MERS-CoV spike protein, subunits and human DPP4

For expression of MERS-CoV proteins, the Sleeping Beauty transposon system was used. The following constructs were generated: prefusion-stabilized MERS-CoV spike trimeric protein (PDB ID: 5W9H_A; residues 18–1291; BM40 signal peptide; C-terminal T7 foldon and a Twin-Strep-tag; MERS-CoV S-2P), MERS-CoV spike monomeric (PDB ID: 5W9H_A; residues 18–1291; BM40 signal peptide; C-terminal Twin-Strep-tag), MERS-CoV S1 (PDB ID: 5W9H_A; residues 18–750; BM40 signal peptide; N-terminal Twin-Strep-tag), MERS-CoV S2 trimeric (PDB ID: 5W9H_A; residues 753– 1291; BM40 signal peptide; C-terminal T7 foldon and a Twin-Strep-tag), and DPP4 dipeptidyl peptidase-4 (NP_001366533; residues 35-765; BM40 signal peptide; N-terminal Twin-Strep-tag). Recombinant protein production was performed by co-transfecting the expression constructs and the transposase plasmid at a 10:1 ratio into HEK293-EBNA cells using FuGENE® HD transfection reagent (Promega GmbH, Madison, USA). Post-transfection, cells underwent stringent puromycin selection (2 µg/mL; Sigma), were expanded in triple flasks, and protein expression was induced with doxycycline (0.5 µg/mL; Sigma). Supernatants from confluent cultures (500 ml) were filtered and purified using Strep-Tactin® XT resin (IBA Lifescience, Göttingen, Germany). After a high salt wash (1 M NaCl 20 mM Tris-HCl pH 8.0) recombinant proteins were eluted using biotin-containing buffer (IBA Lifescience), aliquoted, and stored at −80 °C.

### Single B cell isolation and antibody cloning

Single-cell sorting of antigen-specific B cells and mAb cloning were performed as described previously.^63^ Briefly, B cells were enriched from PBMCs using CD19 microbeads (Miltenyi Biotec) and stained with DAPI, anti-human CD20 (clone 2H7, Alexa Fluor 700; BD Biosciences), anti-human immunoglobulin G (IgG; clone G18-145, PE; BD Biosciences), and prefusion-stabilized MERS-CoV S-2P labeled with DyLight488 and DyLight650 (Thermo Fisher). Antigen-specific B cells were identified by sequential gating on lymphocytes, singlets, live (DAPI−) cells, CD20^+^ B cells, and IgG^+^ cells, followed by selection of double-positive MERS-CoV S-2P-binding cells (DyLight488^+^DyLight650^+^). Single cells were sorted into 96-well plates using a BD FACSAria Fusion and stored at −80 °C until further processing. Complementary DNA (cDNA) from single sorted B cells was generated using random hexamer primers (Thermo Fisher Scientific) and SuperScript IV reverse transcriptase (Thermo Fisher Scientific). Immunoglobulin heavy and light chain variable regions were amplified by semi-nested PCR using Platinum Taq DNA polymerase (Thermo Fisher Scientific) with human V gene segment–specific forward primers and IgG constant region reverse primers.^63,64^ PCR products were subjected to Sanger sequencing and processed using the Antibody Repertoire Analysis Toolkit (AbRAT)^65^ for quality control and sequence annotation (see below). For recombinant expression, variable regions were either re-amplified from first-round PCR products using primers containing sequence- and ligation-independent cloning (SLIC) overhangs, or synthesized as gene fragments (IDT eBlocks) after codon optimization for human cell expression. Amplified PCR products or gene fragments were cloned into human IgG1, Igκ, or Igλ expression vectors^66^ using SLIC^67,68^ and mAbs were subsequently produced by transient transfection of HEK293-6E cells and purified from culture supernatants using Protein G.

### ELISA for binding activity to spike proteins

High-binding 96-well microplates (Corning) were coated overnight with recombinant spike proteins (trimers at 2 µg/mL; monomeric proteins and subunits at 2.5 µg/mL) and blocked prior to incubation with serial dilutions of mAbs or plasma samples. Bound antibodies were detected using HRP-conjugated anti-human IgG (Southern Biotech) and developed with ABTS substrate (Thermo Fisher Scientific). Absorbance was measured at 415 nm with background correction at 695 nm. EC₅₀ and ED₅₀ values were determined by four-parameter logistic regression (GraphPad Prism 10). Binding was defined by OD values ≥ 0.3 at the highest tested concentration and EC₅₀ values < 30 µg/mL. All samples were measured in technical replicates. Plate-to-plate normalization was performed using a human IgG capture ELISA standard curve included on each plate (AffiniPure goat anti-human IgG, Fcγ-specific; Jackson ImmunoResearch), with serial dilutions of human IgG1 (κ) from myeloma plasma (Sigma-Aldrich).

### Biotinylation of proteins

MERS-CoV spike proteins (trimeric and monomeric) as well as mAbs were biotinylated for detection by HRP-conjugated streptavidin in immunoassays. To this end, the desired amount of the respective protein was incubated with EZ-Link™ Sulfo-NHS-Biotin (Thermo Fisher Scientific) according to the manufacturer’s instructions for 30 min at room temperature (RT, 22 °C–25 °C) in the dark. Excess biotin was removed by three washing steps with PBS.

### DPP4 receptor competitive ELISA

High-binding 96-well microplates (Corning) were coated with DPP4 (2 µg/ml; 50 µl) overnight at 4 °C. The following day DPP4 solution was removed and plate washed two times with PBS-Tween 0.05%. Plates were blocked with PBS containing 5% BSA for 1 h at RT. Meanwhile mAbs were pre-incubated with biotinylated S-protein monomer resulting in a solution of 30 µg/ml mAb and 1 µg/ml S-protein in 1% BSA/PBS. Blocking solution was removed and plates washed two times with PBS-T 0.05%. An IgG-standard dilution-series and the preincubated mAb/S-protein-solution in duplicates were transferred onto each ELISA-plate (45 µl/well) and incubated for 1 h at RT. Plates were washed two times with PBS-T 0.05%. Presence of biotinylated S-proteins was detected with Pierce™ High Sensitivity Streptavidin-HRP, Thermo Fisher Scientific, 21130, diluted 1:5000 in PBS containing 1% BSA). Detection reagent was incubated for 30 min at RT, 45 µl/well. Plates were washed two times with PBS-T 0.05% and developed using ABTS solution 150 µl/well (Thermo Fisher Scientific). Absorbance was measured at 415 nm and 695 nm by a Microplate Reader (Tecan). A normalized reduction >0.2 was considered indicative of competition.

### MERS-CoV S Protein competitive ELISA

High-binding 96-well microplates (Corning) were coated with MERS-CoV S protein trimer (2 µg/ml; 50 µl) overnight at 4 °C. The following day MERS-CoV S protein solution was removed and plate washed two times with PBS-Tween 0.05%. Plates were blocked with PBS containing 5% BSA or 2.5% BSA and 2.5% milk for 1 h at RT. Blocking solution was removed and plates washed two times with PBS-T 0.05%. The mAb of interest was incubated in duplicates at a concentration of 30 µg/ml in 45 µl PBS or 1%BSA per well for 1.5 h at RT. Plates were washed two times with PBS-T 0.05% and incubated with six different biotinylated reference antibodies according to their binding profile (concentration ranging from 0.05 to 0.5 µg/ml in PBS containing 1% BSA or 0.5% BSA and 0.5% milk, 45 µl/well; incubation time ranging from 10 to 30 min). Plates were washed two times with PBS-T 0.05% and presence of biotinylated mAbs was detected with Pierce™ High Sensitivity Streptavidin-HRP, Thermo Fisher Scientific, 21130, diluted 1:5000 in PBS containing 1% BSA or 0.5% BSA and 0.5% milk. Detection Ab was incubated for 30 min at RT, 50 µl/well. Plates were washed two times with PBS-T 0.05% and developed using ABTS solution 150 µl/well (Thermo Fisher Scientific). Absorbance was measured at 415 nm and 695 nm by a Microplate Reader (Tecan). All non-competing mAbs were biotinylated and re-tested (0.1 µg/ml) for competition against the whole set of non-competing mAbs. Normalized competition was determined by background-correcting all absorbance values using the signal obtained with streptavidin-HRP and ABTS only, and calculating the percent reduction of the binding signal of the biotinylated reference antibody in the presence of competitor relative to biotinylated reference antibody signal without competitor. A normalized reduction >0.2 was considered indicative of competition. Clustering of antibodies with similar competition patterns was performed using Morpheus Cluster (software.broadinstitute.org/morpheus/), with subsequent refinement of cluster assignments based on agreement across independent experiments, merging highly similar competition profiles and resolving discrepancies by assigning antibodies to the cluster most consistently supported by the data.

### Generation of stable DPP4-expressing HEK293T cells

HEK293T cells (DMEM supplemented with 10% FBS and 1% penicillin–streptomycin) were used to generate a stable cell line expressing human DPP4 (CD26). Cells were co-transfected with a Sleeping Beauty (SB) transposon plasmid encoding human DPP4 (NM_001935.4) and a puromycin resistance cassette, together with the SB100X transposase plasmid, using Lipofectamine 2000 according to the manufacturer’s instructions. Forty-eight hours post-transfection, cells were selected with puromycin (3 µg/mL) for two weeks. Surviving cells were single-cell sorted into 96-well plates and expanded. Individual clones were screened by flow cytometry using an anti-human CD26/DPP4 antibody (FITC conjugate) to assess surface expression. Clones with the highest DPP4 expression were further analyzed for functional receptor activity using MERS-CoV spike pseudoviruses (luciferase reporter readout). Clone #97 displayed the strongest and most stable DPP4 surface expression and was used for all subsequent experiments.

### Pseudovirus neutralization assays

The pseudovirus neutralization assay was carried out as described previously,^69,70^ with minor modifications. Briefly, titrated pseudovirus supernatants bearing MERS-CoV spike proteins were incubated with serial dilutions of mAbs for 60 min at 37 °C and 5% CO₂. The virus-antibody mixtures were then added to HEK293T cells expressing DPP4. After 72 h of incubation at 37 °C and 5% CO₂, infection levels were quantified by measuring relative light units (RLU) using a microplate reader (Berthold) following addition of luciferin/lysis buffer (10 mM MgCl₂, 0.3 mM ATP, 0.5 mM coenzyme A, 17 mM IGEPAL CA-630 (all Sigma-Aldrich), and 1 mM D-luciferin (GoldBio) in Tris-HCl). Background RLU values from uninfected control wells were subtracted. IC_50_ values were calculated as the antibody concentration causing a 50% reduction in signal relative to untreated infected controls, using a non-linear regression model. Plasma and pIgG neutralization curves were fitted in GraphPad Prism using the normalized variable-slope dose-response model

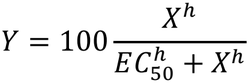

where *Y* denotes percent neutralization, *X* the plasma dilution or antibody concentration, *EC*_50_ the concentration or dilution corresponding to 50% of the normalized response, and ℎ the Hill slope. Neutralization curves for mAbs were fitted in Python using an equivalent implementation of the same Hill-type model. A subset of mAbs exhibited incomplete neutralization with plateaus below 95% and were therefore additionally fitted using a free-top model in which the lower asymptote was fixed at 0% and the upper asymptote was estimated from the data. For these free-top fits, the reported 50% neutralization value was defined as the concentration at which the fitted curve reached an absolute neutralization level of 50%, rather than the relative EC_50_ corresponding to half of the fitted upper plateau, thereby ensuring comparability with values obtained from the normalized model. All binding antibodies were initially screened in technical duplicates for neutralizing activity. For neutralizing antibodies, neutralization was confirmed by at least one additional independent experiment. Antibodies were classified as neutralizing, when all independent replicates reached at least 50% neutralization at a concentration equal to or below 100 µg/mL and when the mean fitted neutralization at 100 µg/mL was ≥95%. Antibodies for which curve fits showed neutralization between ≥50 and <95% neutralization were classified as “incomplete” when IC_50_ values were close to 100 µg/mL or as “plateau” when they reached a distinctive plateau within the tested concentration range. All fitted curves, model selections, and curve classifications were manually reviewed.

### Authentic MERS-CoV Virus Neutralization Assay (VNT100)

The MERS-CoV neutralization assay was conducted as previously described.^30,31^ Briefly, mAbs were prepared as 12-point, two-fold (1:2) serial dilutions and then mixed with 100 TCID_50_ of MERS-CoV and incubated for 1 h at 37 °C. Subsequently, HuH-7 cells were added. Final mAb concentrations tested spanned 90-110 µg/mL down to 0.044-0.054 µg/mL. Cytopathic effect (CPE) on HuH-7 cells was assessed at 4 days post infection (p.i.), and neutralization was defined as complete absence of CPE. Neutralization titers were determined from three independent replicates and expressed as geometric mean reciprocal titers. A monoclonal anti–MERS-CoV spike protein antibody (m336; Nanjing Mingyan Biotechnology Co., Ltd.) was used as a positive control.^18,71^

### Peptide microarray analysis

Peptide microarray analysis was performed as described previously.^32^ In brief, high-density peptide microarrays covering the full-length MERS-CoV spike protein (GenBank ID: AFS88936.1) were used. The spike sequence was represented by overlapping 15-mer peptides with a two–amino acid offset, resulting in complete linear coverage of the protein. Peptide arrays were obtained from PEPperPRINT GmbH and processed according to an established protocol.^72^ Monoclonal antibodies were diluted in the standard incubation buffer specified in the referenced protocol and incubated on the peptide microarrays overnight. IgG binding was detected using an Fc-specific fluorescently labeled anti-human IgG secondary antibody. Arrays were scanned using a fluorescence microarray scanner, and spot intensities were extracted using PepSlide Analyzer software. Background-corrected fluorescence intensities were analyzed as arbitrary fluorescence units (AFU), and peptides exceeding the predefined binding threshold were considered positive. Peptide array reactivity was considered specific only if peptide binding was concordant with domain specificity determined by subunit ELISA.

### MERS-CoV S-2P expression for structural analysis

The MERS-CoV S-2P expression plasmid^36^ encoded MERS-CoV S residues 1–1291, with several substitutions to maintain prefusion stability and boost expression: V1060P, L1061P, and residues 748–751 (RSVR) mutated to ASVG to eliminate furin cleavage. The gene was cloned into mammalian expression vector pαH upstream of a C-terminal foldon trimerization motif from T4 fibritin,^73^ a human rhinovirus 3C (HRV3C) protease cleavage site, an 8X His tag, and a Twin-Strep tag. The plasmid was transiently transfected into 1 L of FreeStyle 293-F cells (Thermo Fisher Scientific). Cells were transfected at a density of 1 million cells/mL using 25 kDa linear polyethylenimine (PEI). Cultures were grown for 6 days in a shaking incubator at 37 °C supplied with 8% CO_2_ and 80% humidity. After 6 days, culture supernatant was separated via centrifugation and passed through a 0.22 μm filter. MERS-CoV S-2P was purified from concentrated supernatant using 3 mL of StrepTactin resin following the manufacturer’s instructions (IBA). The elution fraction was concentrated and was further purified by size-exclusion chromatography (SEC) using a Superose 6 Increase 10/300 GL column (Cytiva) in a buffer composed of 2 mM Tris pH 8.0, 200 mM NaCl, and 0.02% NaN_3_. Purified protein was concentrated, flash frozen in liquid nitrogen, and stored at -80 °C.

### Digestion of antibodies for structural analysis

To digest IgGs to Fabs for structural and kinetics studies, the antibodies were brought to 1 mg/mL with PBS and incubated with a 2000:1 ratio (wt/wt) of IgG to LysC protease at 37 °C for approximately 16 hours. The reaction mixtures were run over Capture-Select CH1 columns (Thermo Fisher Scientific), pre-equilibrated with PBS. The resin was washed with 10 column volumes (CVs) of PBS and eluted with 5 CVs of 100 mM glycine pH 3.0. The eluant was collected in tubes containing 0.5 CVs of 1 M Tris pH 8.0. The Fabs were concentrated and flash frozen at -80 °C.

### Surface Plasmon Resonance

His-tagged MERS-CoV RBD (for RBD-binding antibodies) or MERS-CoV S-2P (for NTD and S2-binding antibodies) was immobilized to a single flow cell of an NTA sensorchip (Cytiva) in a Biacore X100 (GE Healthcare). Two samples containing only running buffer (10 mM HEPES pH 8.0, 150 mM NaCl and 0.005% Tween 20) were injected over the ligand and reference flow cells, followed by injections of serial two-fold dilutions of Fabs. The chip was regenerated between cycles using 0.35 M EDTA and 0.1 M NaOH followed by 0.5 mM NiCl_2_. The resulting data were double-reference subtracted and fit to a 1:1 binding model using the Biacore X100 Evaluation software.

### Cryo-EM for RBD-binding Fabs

A final concentration of 2.5 mg/mL MERS-CoV S-2P was incubated with Fab fragments at a molar ratio of 1:3.3 (MERS-CoV S-2P:Fab), except for E1-1A03, for which a reduced molar ratio of 1:1.5 was used. Complexes were prepared in a buffer containing 2 mM Tris pH 8.0, 200 mM NaCl, 0.02% NaN₃, and 0.0035% (wt/vol) amphipol (Anatrace). To capture prefusion antibody-bound states, S-2P was incubated with individual Fab fragments for antibody-specific, experimentally determined time intervals ranging from 5 to 300 seconds prior to plunge freezing (**Table S3**). Following incubation, samples were applied to glow-discharged Protochips C-Flat 400 mesh 1.2 µm/1.3 µm grids (Electron Microscopy Sciences), blotted for 4 seconds with a blot force of −2 using a Vitrobot Mark IV (Thermo Fisher Scientific), and plunge-frozen into liquid ethane. Micrographs were collected from a single grid per sample on an FEI Titan Krios (Thermo Fisher Scientific) operated at 300 kV and equipped with a Gatan K3 direct electron detector at the end of a Gatan BioContinuum Imaging Filter operated with a 20 eV slit width. Data were acquired at a nominal magnification of 105,000×, corresponding to a calibrated pixel size of 0.83 Å/pixel, with a total electron dose of 80 e⁻/Å².

### Cryo-EM of C1-2B07 Fab in complex with MERS-CoV S1

C1-2B07 Fab was complexed with a MERS-CoV S1 construct encoding residues 1– 751 of the spike protein. To increase the overall molecular mass and facilitate particle alignment, the Fab–S1 complex was co-incubated with a nanobody targeting the CH1 domain of the Fab, followed by addition of a secondary Fab (“Legobody”) binding to the nanobody.^38^ Cryo-EM grids were prepared by complexing a final concentration of 0.5 mg/mL MERS-CoV S1 with C1-2B07 Fab, anti-CH1 nanobody, and Legobody at a molar ratio of 1:1.2:1.2:1.2. Protochips C-Flat 400 mesh 1.2 µm/1.3 µm grids were prepared as described above and imaged at 30° tilt on a Talos Glacios microscope (Thermo Fisher Scientific) operated at 200 kV and equipped with a Falcon IV direct electron detector. Data were acquired at a nominal magnification of 70,000×, corresponding to a calibrated pixel size of 0.94 Å/pixel, with a total electron dose of 49 e⁻/Å². A full description of the data collection parameters can be found in **Table S3**.

### Cryo-EM data processing, model building, and refinement

Cryo-EM data were processed using cryoSPARC v4.0.156,^74,75^ including patch-based motion correction, patch-based CTF estimation, particle picking, and iterative rounds of 2D classification for particle curation. Initial 3D volumes were generated using ab initio reconstruction and further refined through heterogeneous refinement, homogeneous refinement, and non-uniform refinement of the final particle classes. The full processing workflows are shown in **Figures S7–S10**. Initial atomic models of the MERS-CoV proteins were generated using AlphaFold3^76^ for the RBD and PDB ID: 6PXH for the NTD. Starting Fab models were generated using AlphaFold3. Models were fit into the cryo-EM maps using ChimeraX^77^ and subsequently refined using Phenix^78^ and manually adjusted in Coot.^79^ Data collection parameters and structure validation statistics are summarized in **Table S3**.

### In vivo challenge experiment with human DPP4-transduced mice

The animal experiments were performed as described previously.^40,41,80^ 6-8 weeks old female BALB/c mice (Charles River Laboratories, Wilmington, MA, USA) were used for all experiments. All experiments and protocols were approved by the local authorities (animal welfare committee; Marburg: Regierungspräsidium Gießen AZ V54 –19 c 20 15 h 01 MR 20/7 Nr. G 68/2023), conducted according to the recommendations of Federation of European Laboratory Animal Science Associations and Gesellschaft für Versuchstierkunde (Society for Laboratory Animal Science, GV-SOLAS) and in compliance with the German animal welfare act and Directive 2010/63/EU.

Two weeks prior to the start of the experiment, mice were assigned to the experimental groups (5 animals) and housed in isocages (Tecniplast) under SPF conditions according to FELASA recommendations. At the start of the experiment mice were transduced intratracheally with the replication-deficient Adenovirus-hDPP4-mCherry (Adeno-hDPP4; cloned at ViraQuest Inc., North Liberty, IA, USA). Four days post transduction (p.t.) mice were treated with either C1-2A05 (mAb1), E1-1A03 (mAb2), A2-2G06 (mAb3), a three-antibody cocktail in equal mass proportions or DZIF-10c^81,82^ as a non-MERS-reactive control at a total antibody dose of 40 mg/kg intranasally (i.n.) or intraperitoneally (i.p.) under brief isoflurane anesthesia (CP-Pharma, Burgdorf, Germany) as described before.^81^ Five days p.t. mice were infected i.n. with 1.5x10^5^ TCID_50_/mL MERS-CoV under brief isoflurane anesthesia. The mice were clinically examined and weighed daily, to determine clinical scores. However, clinical scores indicated at most only minor impairment throughout the experimental period, suggesting an overall low disease burden on the animals during the study. On day four p.i., animals were euthanized by cervical dislocation under deep isoflurane anesthesia. Histopathological staining of lung tissues was performed as previously described.^83^

### In vivo challenge experiment with K18-hDPP4-tg mice

MERS-CoV S-specific mAbs (three-antibody cocktail in equal mass proportions as above or the single RBD-specific antibody E1-1A03, each n = 5) were applied intraperitoneally to the K18-hDPP4-tg mice (B6;SJL-Tg(KRT18-DPP4)3Pbmj/J, The Jackson Laboratory, RRID: IMSR_JAX:033726) at a total antibody dose of 40 mg/kg formulated in 10 µL/g. Sera of K18-hDPP4-tg mice, which were vaccinated with the modified vaccinia virus Ankara (MVA) wild-type (i.e., without MERS-CoV S protein) served as control for a polyclonal non-MERS-CoV-specific antibody application. After confirming the absence of MERS-CoV-neutralizing antibodies within the serum pool by the 50% plaque-reduction neutralization test (PRNT_50_), mice received 200 µL serum intraperitoneally (n = 4). 24 hours after application all mice were anesthetized and intranasally infected with 30 µL MERS-CoV (1x10^5^ PFU, EMC-2012) in DMEM. Animals were monitored daily for body weight and clinical signs, including cardiovascular, fur/skin, respiratory (upper- and lower-tract signs), behavioral, and neurological changes. Clinical scores were assigned accordingly, with endpoints defined as >20% weight loss and a specified cumulative score.

### Quantitative real-time RT-PCR analysis of viral loads in mouse tissue samples

For Adeno-hDPP4-transduced mice, lung tissue and serum samples of mice were processed as described elsewhere.^84^ To quantify MERS-CoV and mCherry genome copies, RT-PCR were carried out as described previously on a qTOWER³ (Analytik Jena).^85,41^

For K18-hDPP4-tg mice, viral RNA from lung and brain homogenates of MERS-CoV-infected mice was isolated using the KingFisher Flex (Thermo Fisher Scientific) with the NucleoMag RNA kit (MACHEREY-NAGEL). The RNA was amplified via RT-qPCR targeting the MERS-CoV envelope-gene (UpE) with the LunaR-Universal-One-Step RT-qPCR Kit (New England Biolabs) in a CFX96-Touch Real-Time PCR-system. Primers: 5’ GGGTGTACCTCTTAATGCCAATTC and 3’ TCTGTCCTGTCTCCGCCAAT. The procedure included: reverse transcription at 55 °C for 10 minutes, 44 cycles denaturation at 95 °C for 10 seconds, annealing/elongation at 60 °C for 30 seconds. Relative fluorescence units (RFUs) were measured, and a defined amount of RNA from the MERS-CoV virus stock served as a positive control to correlate Ct values and calculate TCID_50_ equivalent units of total RNA as described previously.^43^ RNA amount is represented as TCID_50_-equ./mL.

### 50% tissue culture infectious dose of in vivo samples

For Adeno-hDPP4 mice, lung tissue and serum samples of mice were processed as described previously.^84^ To quantify infectious MERS-CoV TCID_50_ analysis were carried out. For this purpose, the supernatants of the lung homogenates were serially diluted onto Vero C1008 cells. The cytopathic effect was examined four days p.i. and the TCID_50_/25 mg organ was determined.

For K18-hDPP4-tg mice, the right lung lobe and brain tissue from the right hemisphere were sampled after euthanizing the mice, tissue samples were weighed, and homogenized in 1 mL of antibiotic-containing DMEM with the TissueLyser-II (QIAGEN). Infectious MERS-CoV titers in the homogenates were determined by incubation on Vero cells (96-well plates) and calculated as median TCID_50_ units. Homogenized lungs and brains were added in serial 10-fold dilutions and incubated for five days at 37 °C. Afterwards, cytopathic effects were assessed, and TCID_50_ units/mg of organ tissue were calculated using the Reed–Muench method.^86^

### Lung pathology of adeno-hDPP4-transduced mice

Pathological examination of lung tissues was conducted as previously described.^83^ Briefly, the left lung lobe was fixed in 4% formalin for 7 days, followed by paraffin embedding. Sections were cut at a thickness of 4 μm and stained with hematoxylin and eosin (H&E). Stained sections were examined using a Leica DM500 light microscope equipped with a Leica ICC50 W camera (Leica Microsystems, Wetzlar, Germany). Histological evaluation was performed in a blinded manner and scored for the presence of dense tissue consolidation, immune cell infiltration, and vascular inflammation.

## QUANTIFICATION AND STATISTICAL ANALYSIS

Statistical analyses were performed using GraphPad Prism (v10.0) and Python (v3.12; SciPy, pandas, statsmodels, and Pingouin). Common-language effect sizes (CLES) were calculated using pingouin.compute_effsize(). To account for clonal relatedness among antibodies in comparisons of neutralizing versus non-neutralizing antibody sequence features, two-sided clustered Wilcoxon rank-sum tests were performed using the Datta–Satten method^87^ implemented in clusrank::clusWilcox.test(), with clonally related antibodies assigned to the same statistical cluster and antibodies from non-expanded B cells treated as individual clusters. Asymptotic *p* values were calculated. Donor-specific comparisons of CDRH3 lengths were presented descriptively using differences in medians and CLES. To assess the sensitivity of these comparisons to the representation of individual B cell clones, the analysis was repeated after aggregating clonally related antibodies by their median CDRH3 length within each neutralization group. Where applicable, *p* values were adjusted for multiple comparisons using the Holm method implemented in statsmodels.stats.multitest.multipletests(). Adjusted *p* values < 0.05 were considered statistically significant. Additional details on statistical tests, sample sizes, and data presentation are provided in the corresponding figure legends.

Full-length merbecovirus spike protein amino acid sequences were aligned using Clustal Omega (EMBL-EBI, default alignment parameters).^88^ A neighbor-joining tree^89^ was generated from the resulting alignment using the EMBL-EBI web server. For visualization, the tree was rerooted on the England 1 sequence, branches were sorted by clade depth, and the resulting phylogram was exported as an SVG.

Antibody sequence data were processed using AbRAT^65^ for quality control, germline assignment, and annotation of immunoglobulin variable regions. AbRAT was run using default settings and performs V(D)J gene segment identification and sequence annotation based on IgBLAST^90^ and BLAST.^91^ Germline reference sequences from the IMGT database^92^ were retrieved via the AIRR Community reference data resources.^93^ Annotated sequences were subsequently assessed for productive rearrangements, CDR definition, and somatic mutation analysis prior to downstream cloning and expression. Antibody germline F/L class was assigned based on IgBLAST-derived germline alignments, whereas observed amino acid states and substitutions at IMGT position 62 were determined using ANARCI numbering.^94^

