## Supplemental Information for "MVA-MERS-S vaccination induces an IGHV1-69-enriched memory B cell response targeting multiple neutralizing and non-neutralizing epitopes"

### Supplemental Figures



| | |
|---|---|
| Figure S1 | Long-term plasma binding and neutralization and single-cell sorting strategy for MERS-CoV S–reactive memory B cells, related to Figure 1 |
| Figure S2 | Exploratory cross-neutralization screen of vaccine-induced monoclonal antibodies against diverse merbecovirus spikes, related to Figure 2 |
| Figure S3 | Neutralizing antibodies exhibit longer heavy chain CDR3s than non-neutralizing antibodies, related to Figure 2 |
| Figure S4 | Neutralizing and non-neutralizing IGHV1-69 antibodies exhibit distinct light-chain pairing preferences, related to Figure 2 |
| Figure S5 | Peptide array mapping identifies a conserved linear S2 epitope recognized by a subset of vaccine-induced antibodies, related to Figure 3 |
| Figure S6 | Buried surface areas of DPP4 and reference antibodies on MERS-CoV S subunits, related to Figure 3 |
| Figure S7 | Cryo-EM data processing workflow and structure validation for MERS-CoV S-2P bound to A1-1F12, related to Figure 4 |
| Figure S8 | Cryo-EM data processing workflow and structure validation for MERS-CoV S-2P bound to C1-2E11, related to Figure 4 |
| Figure S9 | Cryo-EM data processing workflow and structure validation for MERS-CoV S-2P bound to E1-1A03, related to Figure 4 |
| Figure S10 | Cryo-EM data processing workflow and structure validation for MERS-CoV S1 bound to C1-2B07, related to Figure 4 |
| Figure S11 | IGHV1-69 F/L allelic usage varies across donors but remains largely conserved at IMGT position 62, related to Figure 4 |



### Supplemental Tables



| | |
|---|---|
| Table S1 | Study participants, related to Figure 1 |
| Table S2 | Monoclonal antibodies, related to Figures 2, 3, 4, and 5 |
| Table S3 | Cryo-EM data collection and refinement statistics, related to Figure 4 |

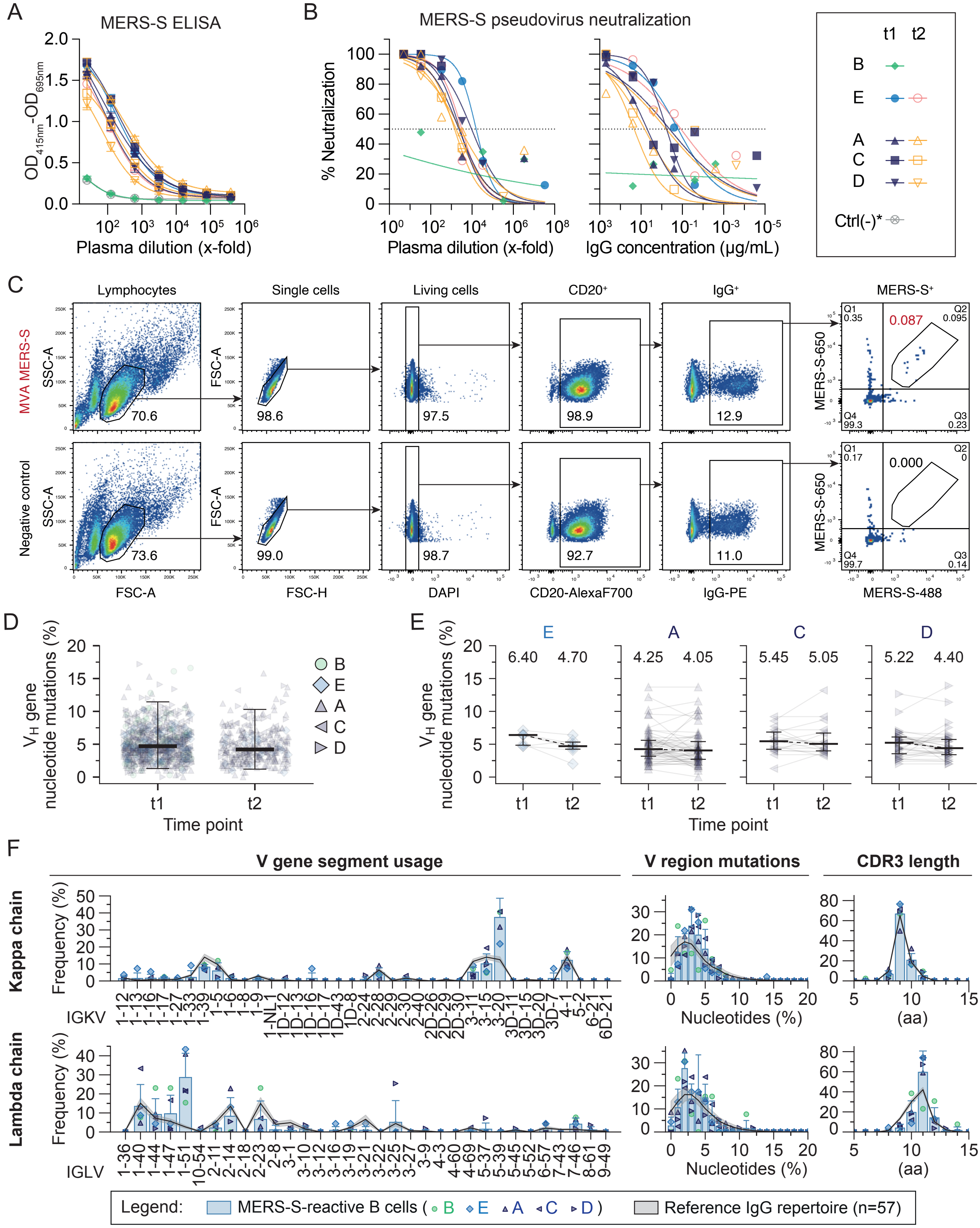


**Figure S1. Long-term plasma binding and neutralization and single-cell sorting strategy for MERS-CoV S–reactive memory B cells, related to Figure 1.** (**A**) Plasma IgG binding to prefusion MERS-CoV spike (MERS-CoV S) measured by ELISA at time points t1 (21–24 months) and t2 (29–32 months) after prime vaccination. Reference-corrected optical density values ($OD_{415}$-$OD_{695}$) are plotted against plasma dilution. (**B**) Neutralization of MERS-CoV S pseudovirus by plasma (left) and purified plasma IgG (pIgG; right). Percent neutralization is plotted against plasma dilution (left panel) or pIgG concentration (right panel). Symbols represent means of technical triplicates, lines represent nonlinear curve fits from Prism (agonist versus normalized response with variable slope). The grey dotted line indicates the 50% neutralization threshold. (**C**) Representative flow cytometry gating strategy for isolation of single $CD20^+IgG^+$MERS-CoV $S^+$ memory B cells using differentially labeled MERS-CoV S probes (labeled with DyLight 650 or 488). Top row shows a representative vaccinee sample; bottom row shows a negative control. Frequencies of MERS-CoV $S^+$ cells among $IgG^+$ B cells are indicated.

**Figure S1 (continued).**

(**D**) Overall somatic hypermutation levels of recovered MERS-CoV S–reactive heavy chain sequences shown as $V_H$ nucleotide mutation frequencies at t1 and t2 (pooled across individuals). Bars indicate medians and whiskers represent the 0.25 and 0.75 quantiles. (**E**) $V_H$ nucleotide mutation frequencies stratified by donor, with lines indicating persistent clones detected at both time points. Bars indicate medians (values are given above the plots) and whiskers represent the 0.25 and 0.75 quantiles. (**F**) Light chain repertoire features of MERS-CoV S–reactive B cells compared to a reference IgG repertoire, including V gene segment usage (kappa and lambda), V region nucleotide mutation distributions, and CDR3 length distributions.

Symbols denote individual vaccinees as indicated. Reference IgG repertoire data[34] are shown in gray.

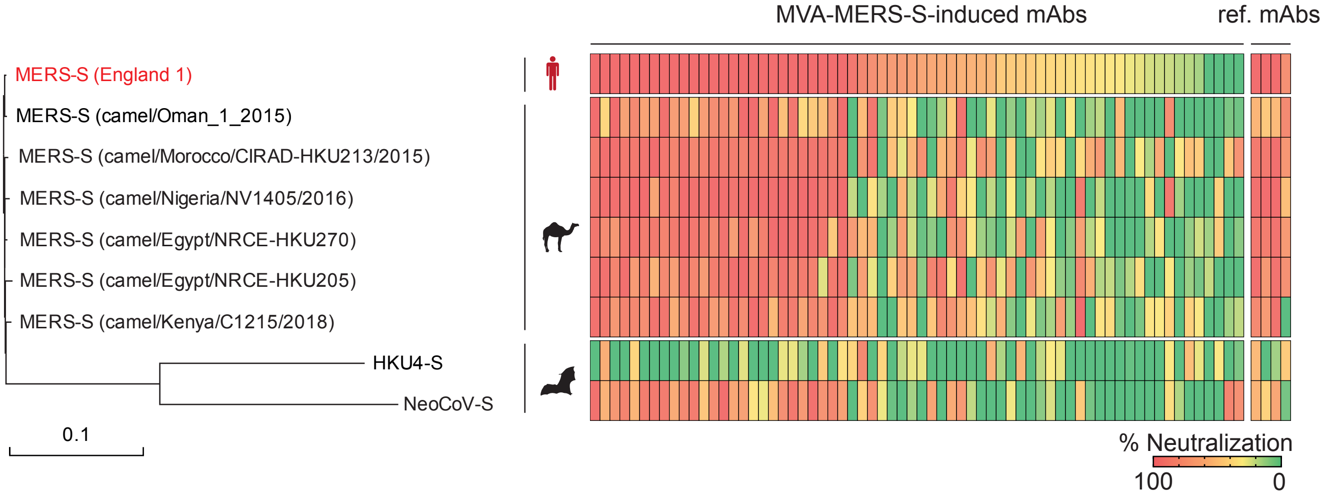


**Figure S2. Exploratory cross-neutralization screen of vaccine-induced monoclonal antibodies against diverse merbecovirus spikes, related to Figure 2.** A panel of 66 randomly selected MERS-CoV S–binding monoclonal antibodies (mAbs) isolated after MVA-MERS-S vaccination was tested in a single-concentration pseudovirus neutralization assay against lentiviral particles pseudotyped with spikes from MERS-CoV (England 1), multiple geographically diverse dromedary MERS-CoV isolates, and the bat-derived merbecoviruses HKU4 and NeoCoV. Percent neutralization at a fixed antibody concentration is shown as a heatmap. Reference MERS-CoV neutralizing antibodies were included for benchmarking (right). A neighbor-joining tree based on full-length spike amino acid sequences aligned using Clustal Omega is shown on the left to illustrate sequence relationships among the tested spikes. The tree was rerooted on the England 1 sequence for visualization; the scale bar indicates amino acid differences per site.

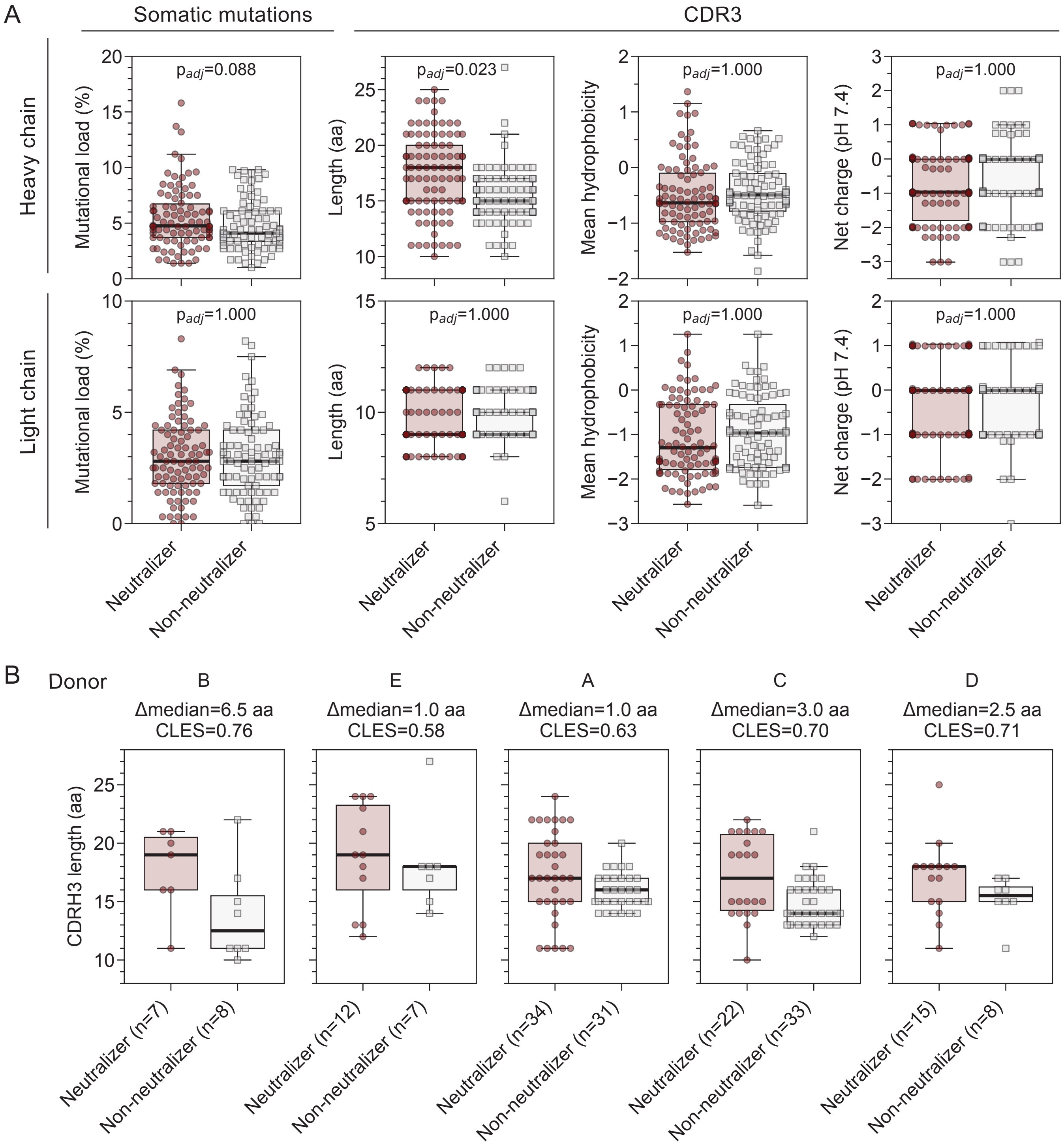



**Figure S3. Neutralizing antibodies exhibit longer heavy chain CDR3s than non-neutralizing antibodies, related to Figure 2.** (**A**) Somatic mutation loads (percent nucleotide divergence from germline) and CDR3 features of 177 MERS-CoV S–binding monoclonal antibodies (mAbs) were compared between pseudovirus-neutralizing ($IC_{50}$ ≤ 100 µg/mL) and non-neutralizing mAbs. Top row: heavy chain variable region ($V_H$) mutational load and CDRH3 properties (length, mean hydrophobicity, and net charge at pH 7.4). Bottom row: corresponding analyses for the light chain variable region ($V_L$) mutational load and CDRL3 properties. Holm-adjusted *p* values ($p_{adj}$) from two-sided clustered Wilcoxon rank-sum tests (Datta-Satten method) accounting for clonal relatedness among antibodies are reported. (**B**) Descriptive subgroup analysis of CDRH3 lengths stratified by individual. Difference in medians and the common language effect sizes (CLES) are reported.

Each symbol in (A) and (B) represents one mAb. Of the 177 antibodies analyzed, 157 originated from 110 distinct expanded B cell clones and 20 from non-expanded B cells. For statistical comparisons in (A), clonally related antibodies were assigned to the same statistical cluster, whereas antibodies from non-expanded B cells were treated as individual clusters. Boxplots indicate interquartile ranges (IQR) with medians highlighted as bold black lines and whiskers extending to the most extreme observations within 1.5 × IQR of the respective quartiles.

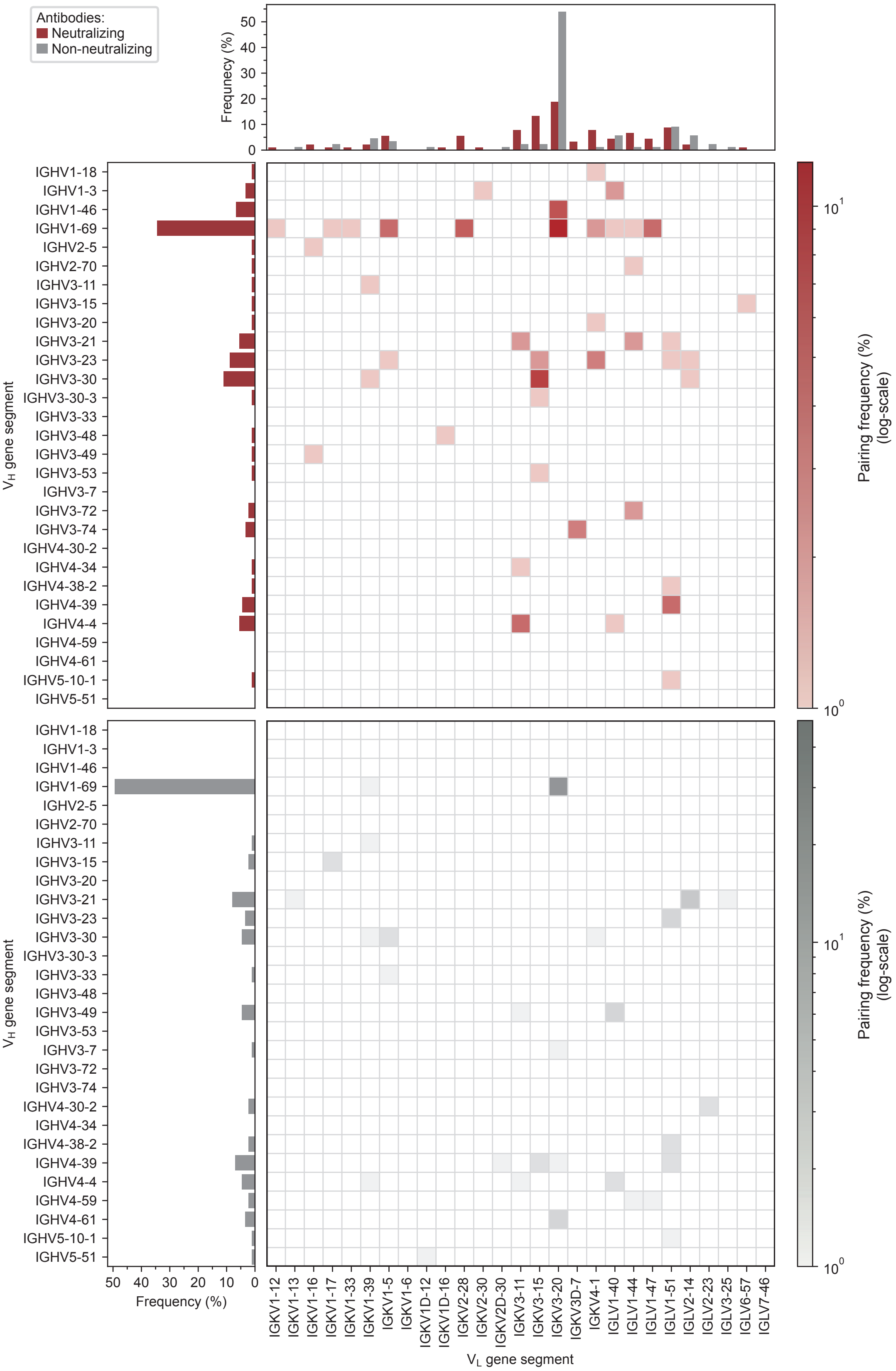



**Figure S4. Neutralizing and non-neutralizing IGHV1-69 antibodies exhibit distinct light-chain pairing preferences, related to Figure 2.** Heatmaps show the frequencies of paired heavy-chain ($V_H$; y-axis) and light-chain ($V_L$; x-axis) gene segment combinations among neutralizing (top, red) and non-neutralizing (bottom, gray) MVA-MERS-S–induced monoclonal antibodies. Color intensities are logarithmically scaled from 1% to the maximum pairing frequency observed within each group. White cells indicate pairings not observed. Marginal bar plots summarize $V_H$ and $V_L$ gene segment usage frequencies for each group.

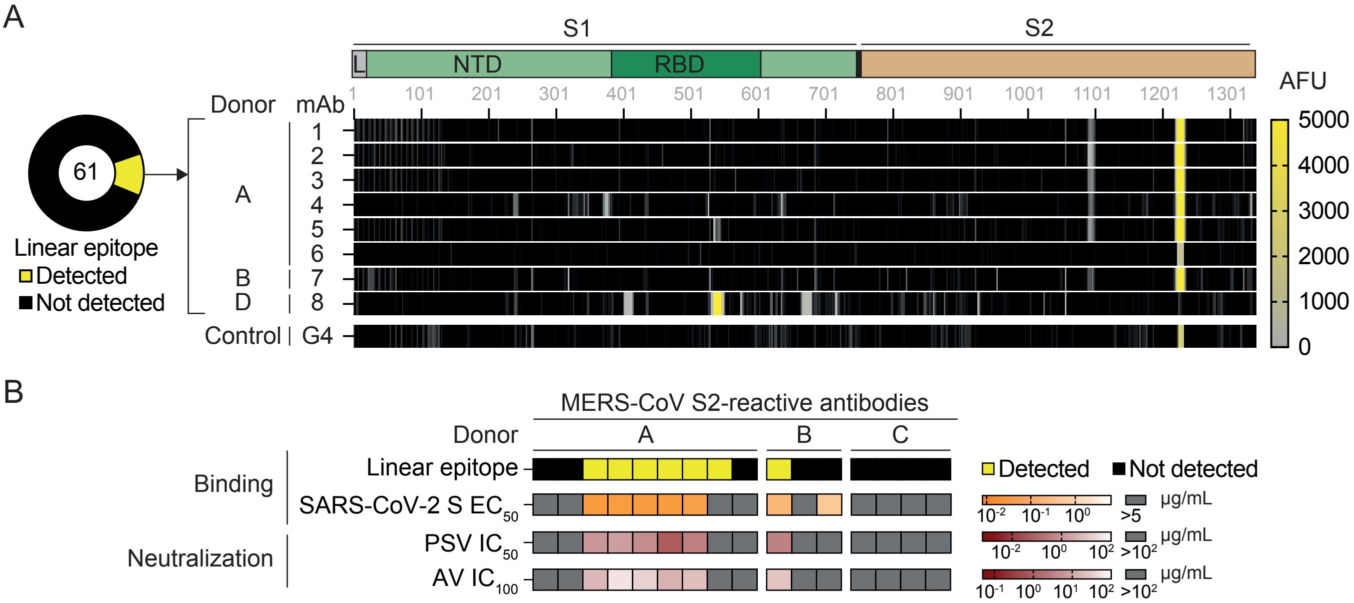



**Figure S5. Peptide array mapping identifies a conserved linear S2 epitope recognized by a subset of vaccine-induced antibodies, related to Figure 3.** (**A**) A subset of 61 MERS-CoV S–reactive monoclonal antibodies (mAbs) was screened for binding to overlapping linear 15-mer peptides spanning the full-length MERS-CoV spike protein. Heatmap shows peptide array fluorescence intensity (arbitrary fluorescence units, AFU) across spike residue positions (top), with S1/S2 and NTD/RBD boundaries indicated. Each row represents one mAb, grouped by donor. A reference antibody (G4) was included as control. The pie chart summarizes the fraction of mAbs with detectable linear peptide binding. (**B**) Summary of mAbs with detectable linear peptide binding and their functional profiles. Linear epitope detection (yellow/black) is shown alongside binding activity to SARS-CoV-2 spike ($EC_{50}$), and neutralization activity in MERS CoV pseudovirus (PSV; $IC_{50}$) and authentic virus (AV; $IC_{100}$) assays, as indicated by the color scales. Neutralization data is based on Figure 2.

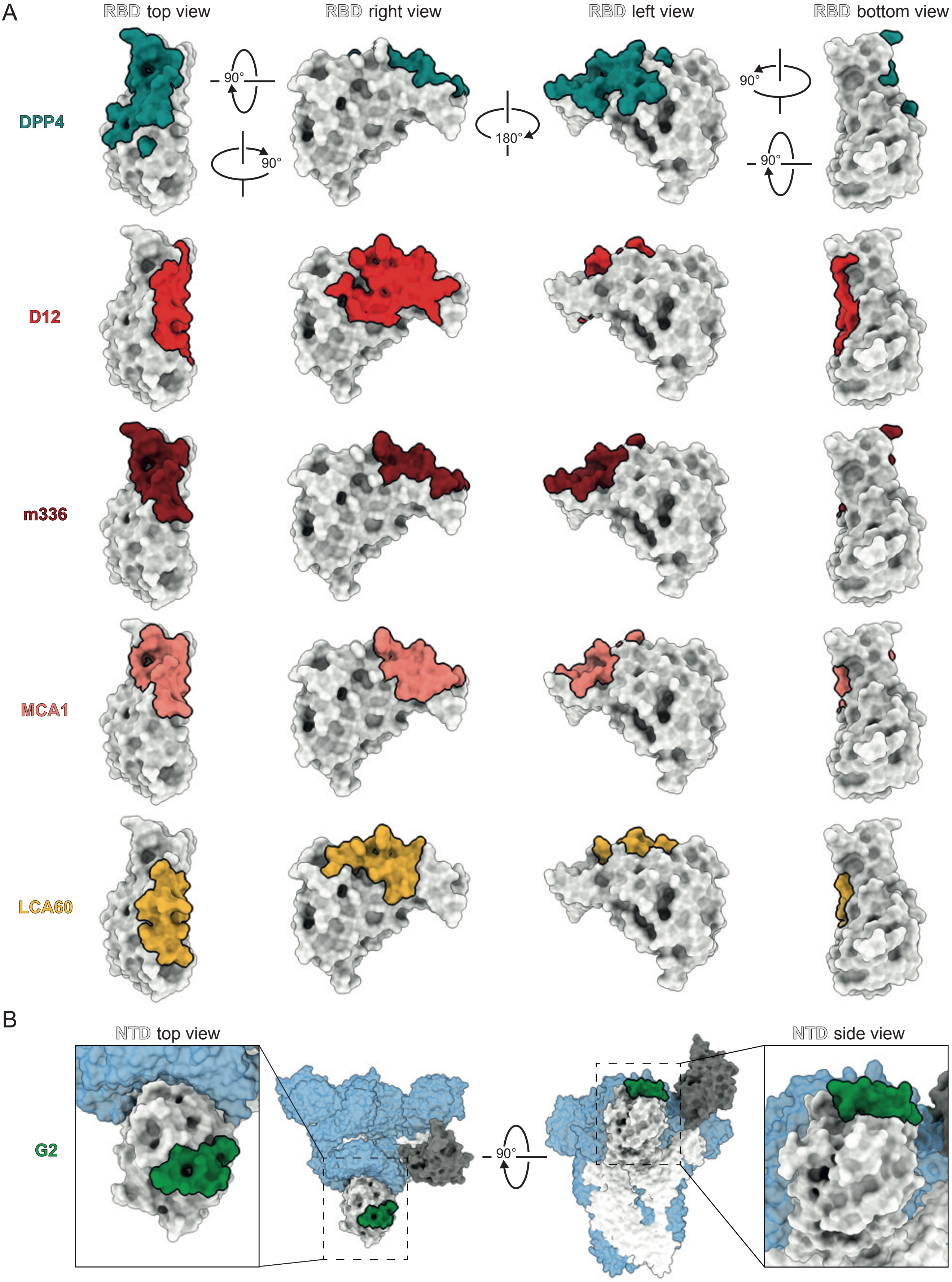


**Figure S6: Burried surface areas of DPP4 and reference antibodies on MERS-S subunits, related to Figure 3.** (**A**) Buried surface areas (BSA) on the MERS-CoV S receptor binding domain (RBD; based on PDB-ID 5X5F) with DPP4 (PDB: 4KR0) as well as reference antibodies D12 (PDB: 4ZPY), m336 (PDB: 4AXK), MCA1 (PDB: 5GMG), and LCA60 (PDB: 6NB4) as determined with ChimeraX. The RBD (light gray) is shown in four orientations, designated top, right, left, and bottom views for visualization purposes. (**B**) Buried surface area (BSA) of reference antibody G2 on the MERS-CoV S N-terminal domain (NTD; based on PDB-ID 5X5F). The two neighboring spike protomers are shown in transparent blue for orientation. In the epitope-bearing protomer, the NTD is shown in light gray and the RBD in gray for a reference, while the remainder of the protomer is shown in white.

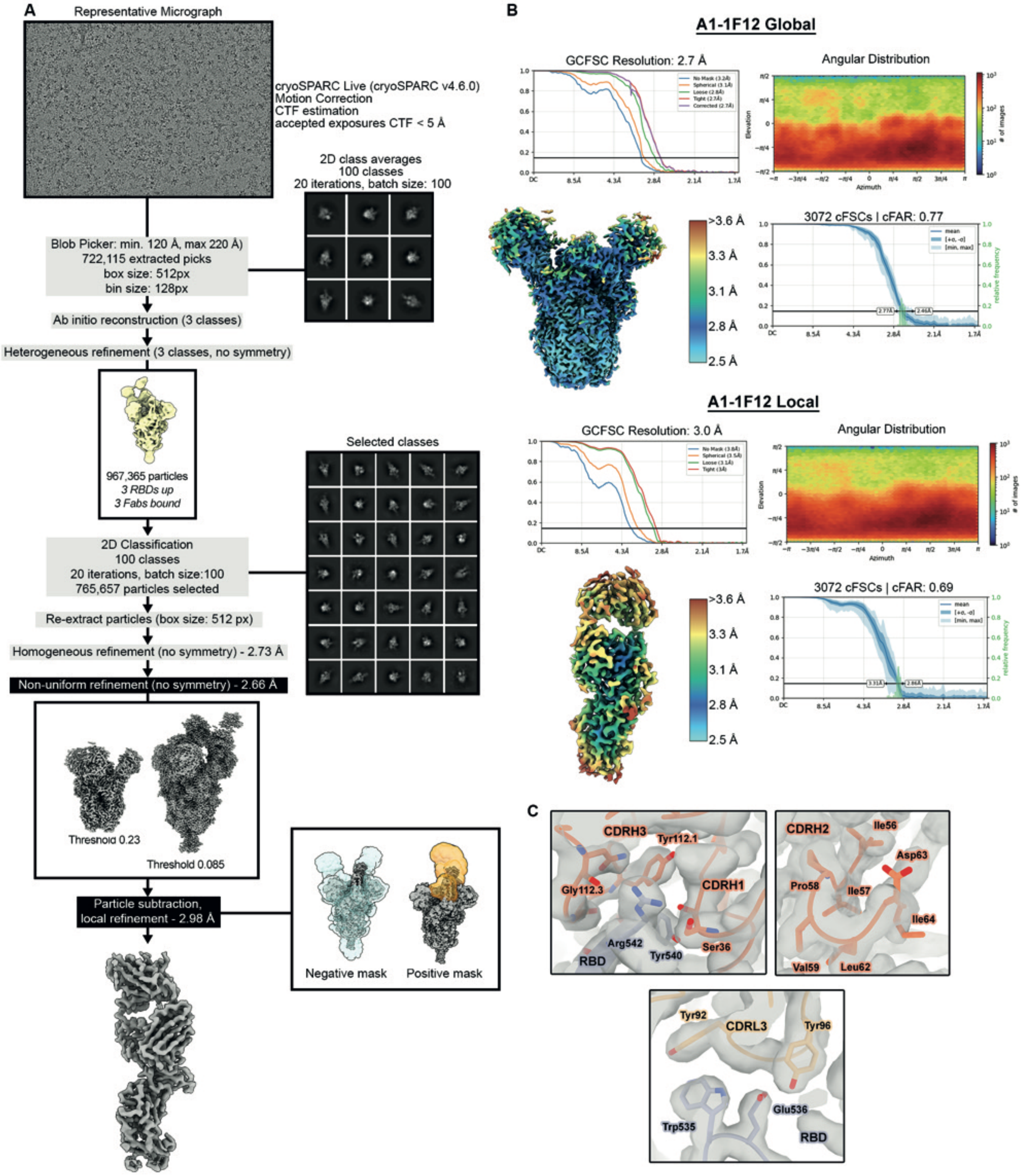



**Figure S7. Cryo-EM data processing workflow and structure validation for MERS-CoV S-2P bound to A1-1F12, related to Figure 4.** (**A**) Cryo-EM processing workflow for the global and local reconstructions for A1-1F12. (**B**) Gold-standard FSC curves, angular distributions, local resolution maps, and conical FSC plots for the global (top) and local (bottom) reconstructions. (**C**) Representative cryo-EM density and fitted model for A1-1F12 CDRs at the Fab–RBD interface.
See Methods for additional data collection, processing, and refinement information.

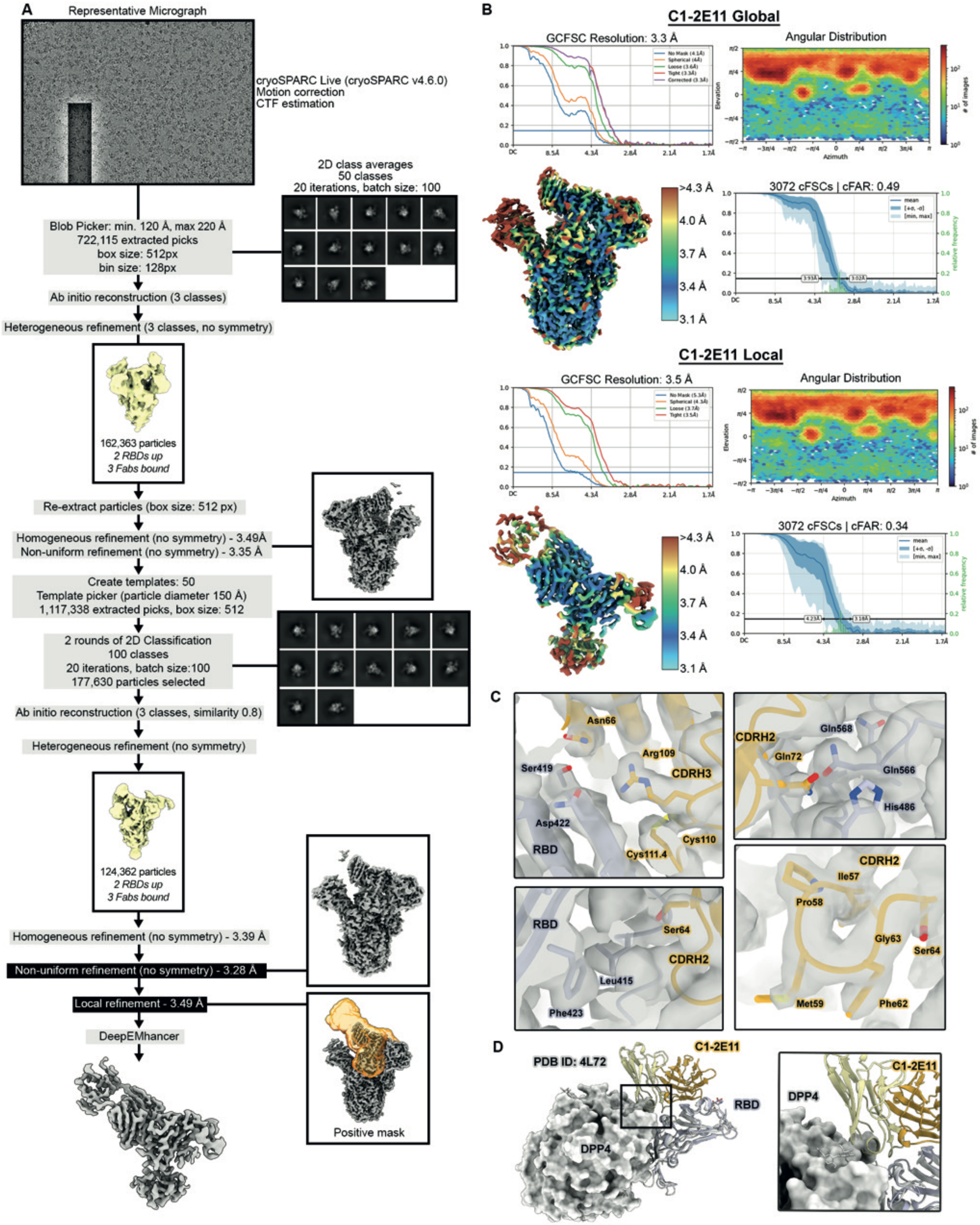


**Figure S8. Cryo-EM data processing workflow and structure validation for MERS-CoV S-2P bound to C1-2E11, related to Figure 4.** (**A**) Cryo-EM processing workflow for the global and local reconstructions for C1-2E11. (**B**) Gold-standard FSC curves, angular distributions, local resolution maps, and conical FSC plots for the global (top) and local (bottom) reconstructions. (**C**) Representative cryo-EM density and fitted model for C1-2E11 CDRs at the Fab–RBD interface. (**D**) Superposition of RBD–C1-2E11 with RBD–DPP4 (PDB ID 4L72). Structures were superimposed using ChimeraX. The black box and corresponding inset show the steric overlap with DPP4 in gray with the light chain of C1-2E11 in light yellow.
See Methods for additional data collection, processing, and refinement information.

**Figure S9 not shown pending patent application**

**Figure S9. Cryo-EM data processing workflow and structure validation for MERS-CoV S-2P bound to E1-1A03, related to Figure 4.** (**A**) Cryo-EM processing workflow for the global and local reconstructions for E1-1A03. (**B**) Gold-standard FSC curves, angular distributions, local resolution maps, and conical FSC plots for the global (top) and local (bottom) reconstructions. (**C**) Representative cryo-EM density and fitted model for E1-1A03 CDRs at the Fab–RBD interface.
See Methods for additional data collection, processing, and refinement information.

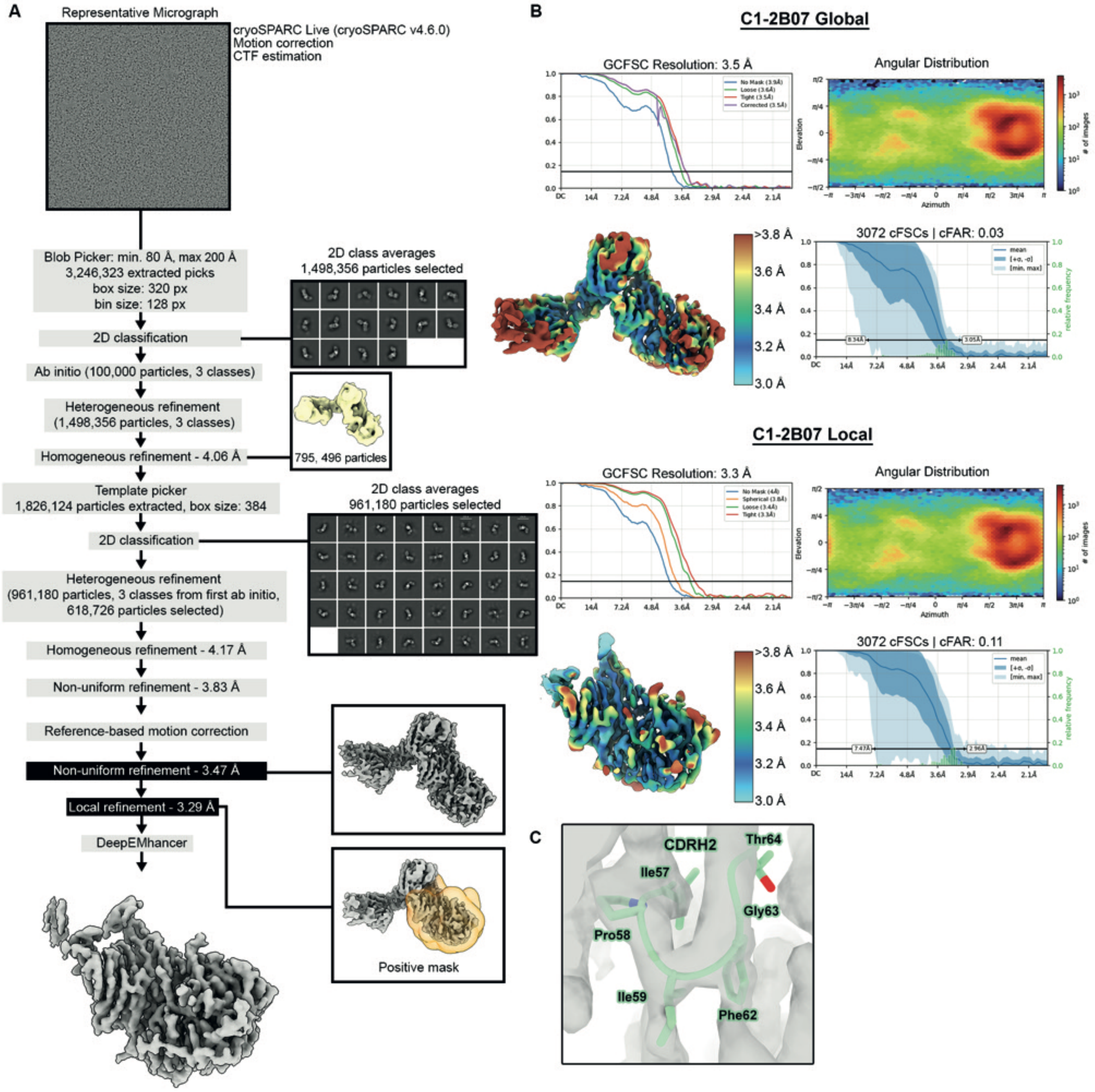


**Figure S10. Cryo-EM data processing workflow and structure validation for MERS-CoV S1 bound to C1-2B07, related to Figure 4.** (**A**) Cryo-EM processing workflow for the global and local reconstructions for C1-2B07. (**B**) Gold-standard FSC curves, angular distributions, local resolution maps, and conical FSC plots for the global (top) and local (bottom) reconstructions. (**C**) Representative cryo-EM density and fitted model for C1-2B07 CDRH2 at the Fab–NTD interface.
See Methods for additional data collection, processing, and refinement information.

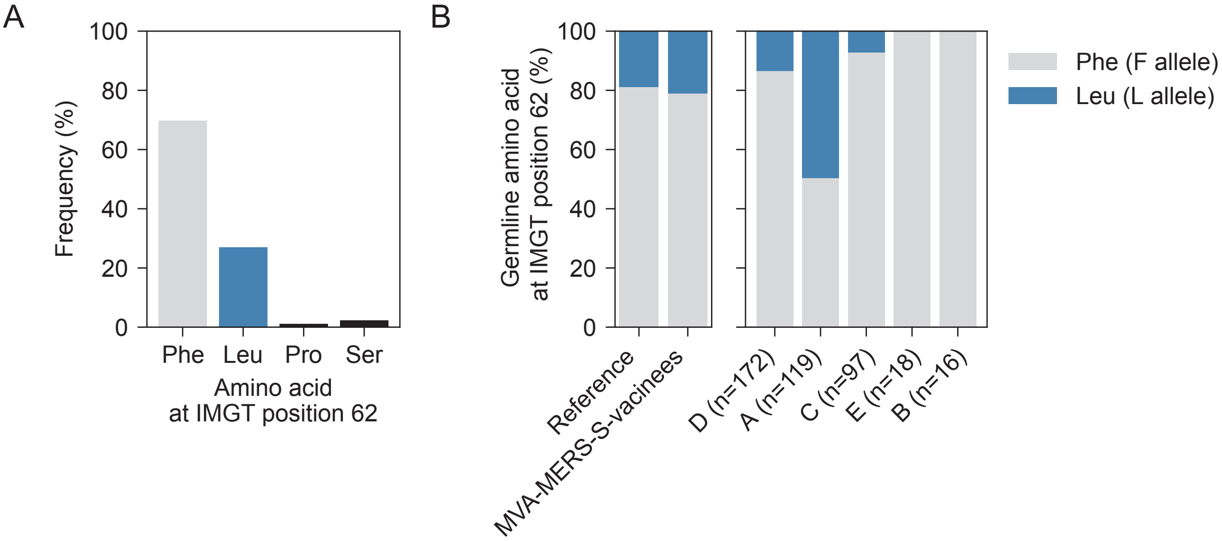


**Figure S11. IGHV1-69 F/L allelic usage varies across donors but remains largely conserved at IMGT position 62, related to Figure 4.** (**A**) Amino acids at IMGT position 62 among neutralizing IGHV1-69 monoclonal antibodies (mAbs) and their clonal members (n = 89) from all five donors. (**B**) Proportion of IGHV1-69 F (Phe) and L (Leu) allelic classes (IMGT position 62) in an IgG reference repertoire (n = 23,156 unique heavy chain reads, 57 donors), the full MERS-CoV S–reactive antibody set (n = 422, five donors), and across the five individual donors. Numbers in parentheses indicate the number of included sequences per individual. Only sequences with unambiguous ANARCI-based IMGT annotation were included in (A) and (B).

**Table S1. Study participants, related to Figure 1**

| **Study participant** | | | **Vaccination 1** | | **Vaccination 2** | | | **Vaccination 3** | | | **1st Blood draw** | | **2nd Blood draw** | |
|---|---|---|---|---|---|---|---|---|---|---|---|---|---|---|
| Study ID | Sex | Year of birth | Dosis | Date | Dosis | Date | Time post vaccination | Dosis | Date | Time post vaccination | Date | Time post vaccination | Date | Time post vaccination |
| B | F | 1991 | LD | Feb-18 | LD | Mar-18 | 28 d | - | - | - | Mar-20 | 24 m + 17 d | - | - |
| E | F | 1999 | LD | Mar-18 | LD | Mar-18 | 28 d | HD | Mar-19 | 12 m + 16 d | Mar-20 | 24 m + 2 d | Nov-20 | 32 m + 8 d |
| D | F | 1991 | HD | Jun-18 | HD | Jun-18 | 28 d | HD | Mar-19 | 9 m + 8 d | Mar-20 | 20 m + 28 d | Nov-20 | 29 m + 5 d |
| C | F | 1986 | HD | Jun-18 | HD | Jun-18 | 28 d | HD | Mar-19 | 9 m + 14 d | Mar-20 | 21 m + 0 d | Nov-20 | 29 m + 6 d |
| A | F | 1981 | HD | Jun-18 | HD | Jun-18 | 28 d | HD | Mar-19 | 9 m + 17 d | Mar-20 | 21 m + 3 d | Nov-20 | 29 m + 9 d |

*LD = low dose, HD = high dose

**Table S2. Monoclonal antibodies, related to Figures 2, 3, 4, and 5.**

| # | Donor study ID | mAb name | Heavy chain V gene | Light chain V gene | Spike binding | Subdomain binding | Epitope cluster | Pseudovirus neutralization | Geometric mean IC50 (µg/mL) | Mean neutralization at 100 µg/mL | Authentic virus neutralization | Geometric mean IC100 (µg/mL) |
|---|---|---|---|---|---|---|---|---|---|---|---|---|
| **1** | A | A1-1C05 | IGHV1-69 | IGKV2-28 | Trimer and monomer | RBD | Ref-4 | Complete | 0.0021 | 99.9 | Neutralizer | 3.27 |
| **2** | A | A2-2C06 | IGHV1-69 | IGKV1-5 | Trimer and monomer | RBD | n.d. | Complete | 0.0024 | 100.0 | Neutralizer | 9.92 |
| **3** | A | A1-1F12 | IGHV1-69 | IGKV4-1 | Trimer and monomer | RBD | Ref-4 | Complete | 0.0031 | 100.0 | Neutralizer | 1.80 |
| **4** | A | A2-2D04 | IGHV1-69 | IGKV2-28 | Trimer and monomer | RBD | n.d. | Complete | 0.0039 | 100.0 | Neutralizer | 3.12 |
| **5** | A | A2-2C08 | IGHV1-69 | IGKV2-28 | Trimer only | RBD | n.d. | Complete | 0.0070 | 100.0 | Neutralizer | 4.96 |
| **6** | A | A2-3C01 | IGHV4-4 | IGKV3-11 | Trimer and monomer | RBD | n.d. | Complete | 0.0134 | 99.5 | Neutralizer | 100.00 |
| **7** | A | A2-2H03 | IGHV1-3 | IGLV1-40 | Trimer and monomer | RBD | n.d. | Complete | 0.0139 | 99.9 | Non-neutralizing | n/a |
| **8** | A | A1-1B04 | IGHV3-23 | IGKV4-1 | Trimer and monomer | RBD | n.d. | Complete | 0.0161 | 99.8 | Non-neutralizing | n/a |
| **9** | A | A2-2H01 | IGHV1-46 | IGKV3-20 | Trimer and monomer | S2 | n.d. | Complete | 0.0175 | 99.8 | Neutralizer | 7.87 |
| **10** | A | A1-1F07 | IGHV1-3 | IGLV1-40 | Trimer and monomer | RBD | n.d. | Complete | 0.0262 | 99.9 | Non-neutralizing | n/a |
| **11** | A | A1-1F08 | IGHV3-23 | IGKV4-1 | Trimer and monomer | RBD | n.d. | Complete | 0.0430 | 99.9 | Neutralizer | 25.98 |
| **12** | A | A1-1G02 | IGHV1-69 | IGKV3-20 | Trimer and monomer | RBD | n.d. | Complete | 0.0473 | 99.9 | Neutralizer | 3.15 |
| **13** | A | A1-1B03 | IGHV4-4 | IGKV3-11 | Trimer and monomer | RBD | n.d. | Complete | 0.0788 | 99.4 | Non-neutralizing | n/a |
| **14** | A | A1-1E03 | IGHV1-69 | IGKV3-20 | Trimer and monomer | RBD | Ref-4 | Complete | 0.0837 | 99.7 | Neutralizer | 5.17 |
| **15** | A | A2-1F07 | IGHV4-4 | IGKV3-11 | Trimer and monomer | RBD | 4 | Complete | 0.0844 | 99.8 | Neutralizer | 79.37 |
| **16** | A | A2-3A09 | IGHV1-46 | IGKV3-20 | Trimer and monomer | S2 | n.d. | Complete | 0.1121 | 98.3 | Neutralizer | 12.50 |
| **17** | A | A1-1C03 | IGHV4-4 | IGKV3-11 | Trimer and monomer | RBD | n.d. | Complete | 0.1512 | 99.6 | Neutralizer | 37.49 |
| **18** | A | A2-2G06 | IGHV1-46 | IGKV3-20 | Trimer and monomer | S2 | 3 | Complete | 0.2627 | 97.4 | Neutralizer | 25.00 |
| **19** | A | A1-1F04 | IGHV1-69 | IGKV2-28 | Trimer and monomer | RBD | Ref-3 | Complete | 0.3331 | 98.5 | Neutralizer | 1.80 |
| **20** | A | A2-2B07 | IGHV3-23 | IGKV3-15 | Trimer and monomer | RBD | 4 | Complete | 0.3388 | 99.7 | Non-neutralizing | n/a |
| **21** | A | A2-2C07 | IGHV1-46 | IGKV3-20 | Trimer and monomer | S2 | 3 | Complete | 0.4545 | 96.5 | Neutralizer | 9.92 |
| **22** | A | A2-2G01 | IGHV1-46 | IGKV3-20 | Trimer and monomer | S2 | n.d. | Complete | 0.6828 | 97.0 | Neutralizer | 39.69 |
| **23** | A | A2-2E02 | IGHV3-30 | IGKV1-39 | Trimer and monomer | RBD | n.d. | Complete | 1.4850 | 95.1 | Non-neutralizing | n/a |
| **24** | A | A2-3B08 | IGHV1-69 | IGKV1-5 | Trimer only | RBD | n.d. | Incomplete | 1.9000 | 89.4 | Neutralizer | 31.50 |
| **25** | A | A2-1F09 | IGHV4-39 | IGLV1-51 | Trimer and monomer | RBD | n.d. | Incomplete | 3.8753 | 85.9 | Non-neutralizing | n/a |
| **26** | A | A2-2G12 | IGHV3-23 | IGLV2-14 | Trimer only | RBD | n.d. | Incomplete | 5.0185 | 87.8 | Non-neutralizing | n/a |
| **27** | A | A1-1C07 | IGHV5-10-1 | IGLV1-51 | Trimer and monomer | RBD | n.d. | Incomplete | 6.7777 | 85.5 | Non-neutralizing | n/a |
| **28** | A | A1-1F05 | IGHV4-39 | IGLV1-51 | Trimer and monomer | RBD | 2 | Incomplete | 8.7098 | 68.9 | Neutralizer | 100.00 |
| **29** | A | A1-1F03 | IGHV3-23 | IGKV3-15 | Trimer and monomer | RBD | n.d. | Incomplete | 10.6475 | 72.7 | Non-neutralizing | n/a |
| **30** | A | A2-2B11 | IGHV3-30 | IGKV3-15 | Trimer only | Unresolved | Ref-2a | Incomplete | 13.5180 | 82.6 | Non-neutralizing | n/a |
| **31** | A | A1-1A06 | IGHV3-30 | IGKV3-15 | Trimer and monomer | RBD | Ref-2b | Incomplete | 25.1607 | 65.3 | Non-neutralizing | n/a |
| **32** | A | A2-3C07 | IGHV3-72 | IGLV1-44 | Trimer and monomer | S1/non-RBD | n.d. | Plateau | 0.0013 | 76.1 | Neutralizer | 31.50 |
| **33** | A | A1-1G06 | IGHV3-15 | IGLV6-57 | Trimer and monomer | S1/non-RBD | Ref-1 | Plateau | 0.0107 | 70.5 | Neutralizer | 18.89 |
| **34** | A | A1-1C09 | IGHV3-72 | IGLV1-44 | Trimer and monomer | S1/non-RBD | Ref-1 | Plateau | 0.0152 | 55.6 | Neutralizer | 23.57 |
| **35** | A | A2-2B08 | IGHV3-30 | IGKV1-5 | Monomer only | S2 | n.d. | Non-neutralizing | n/a | 6.0 | Non-neutralizing | n/a |
| **36** | A | A2-3B01 | IGHV3-33 | IGKV1-5 | Monomer only | RBD | n.d. | Non-neutralizing | n/a | 9.6 | Non-neutralizing | n/a |
| **37** | A | A2-3B03 | IGHV3-30 | IGKV1-5 | Monomer only | S2 | n.d. | Non-neutralizing | n/a | 21.9 | Non-neutralizing | n/a |
| **38** | A | A2-2A01 | IGHV4-39 | IGLV1-51 | Monomer only | S1/non-RBD | n.d. | Non-neutralizing | n/a | 22.4 | Non-neutralizing | n/a |
| **39** | A | A2-2B09 | IGHV3-15 | IGKV1-17 | Monomer only | S2 | n.d. | Non-neutralizing | n/a | 1.7 | Non-neutralizing | n/a |
| **40** | A | A1-1G05 | IGHV3-15 | IGKV1-17 | Trimer only | S1/non-RBD | 6.1 | Non-neutralizing | n/a | 0.0 | Non-neutralizing | n/a |
| **41** | A | A1-1E05 | IGHV1-69 | IGKV3-20 | Trimer and monomer | Unresolved | n.d. | Non-neutralizing | n/a | 0.0 | Non-neutralizing | n/a |
| **42** | A | A2-3A10 | IGHV3-21 | IGLV2-14 | Trimer and monomer | S1/non-RBD | n.d. | Non-neutralizing | n/a | 0.0 | Non-neutralizing | n/a |
| **43** | A | A2-1H01 | IGHV3-23 | IGLV1-51 | Trimer and monomer | S1/non-RBD | n.d. | Non-neutralizing | n/a | 0.0 | Non-neutralizing | n/a |
| **44** | A | A2-2A10 | IGHV3-21 | IGLV2-14 | Trimer and monomer | RBD | n.d. | Non-neutralizing | n/a | 0.0 | Non-neutralizing | n/a |
| **45** | A | A2-2H07 | IGHV5-10-1 | IGLV1-51 | Trimer and monomer | S1/non-RBD | n.d. | Non-neutralizing | n/a | 0.0 | Non-neutralizing | n/a |
| **46** | A | A1-1D03 | IGHV1-69 | IGKV3-20 | Trimer and monomer | RBD | n.d. | Non-neutralizing | n/a | 0.0 | Non-neutralizing | n/a |
| **47** | A | A1-1E04 | IGHV3-21 | IGLV2-14 | Trimer and monomer | S1/non-RBD | n.d. | Non-neutralizing | n/a | 0.0 | Non-neutralizing | n/a |
| **48** | A | A1-1B01 | IGHV3-30 | IGKV1-39 | Trimer and monomer | S1/non-RBD | n.d. | Non-neutralizing | n/a | 6.3 | Non-neutralizing | n/a |
| **49** | A | A2-1A05 | IGHV3-21 | IGLV2-14 | Trimer and monomer | RBD | 6.1 | Non-neutralizing | n/a | 7.0 | Non-neutralizing | n/a |
| **50** | A | A1-1C11 | IGHV1-69 | IGKV3-20 | Trimer and monomer | S1/non-RBD | n.d. | Non-neutralizing | n/a | 8.3 | Non-neutralizing | n/a |
| **51** | A | A2-1C07 | IGHV1-69 | IGKV3-20 | Trimer and monomer | S1/non-RBD | 6.1 | Non-neutralizing | n/a | 9.7 | Non-neutralizing | n/a |
| **52** | A | A2-3A11 | IGHV3-49 | IGKV3-11 | Trimer and monomer | S1/non-RBD | n.d. | Non-neutralizing | n/a | 10.7 | Non-neutralizing | n/a |
| **53** | A | A2-2C11 | IGHV1-69 | IGKV3-20 | Trimer and monomer | S1/non-RBD | 6.1 | Non-neutralizing | n/a | 10.8 | Non-neutralizing | n/a |
| **54** | A | A1-1A12 | IGHV1-69 | IGKV3-20 | Trimer and monomer | S1/non-RBD | n.d. | Non-neutralizing | n/a | 12.5 | Non-neutralizing | n/a |
| **55** | A | A1-1D07 | IGHV3-23 | IGLV1-51 | Trimer and monomer | S1/non-RBD | n.d. | Non-neutralizing | n/a | 13.9 | Non-neutralizing | n/a |
| **56** | A | A2-2G08 | IGHV1-69 | IGKV3-20 | Trimer and monomer | RBD | n.d. | Non-neutralizing | n/a | 15.8 | Non-neutralizing | n/a |
| **57** | A | A2-1G05 | IGHV1-69 | IGKV3-20 | Trimer and monomer | S1/non-RBD | 6.2 | Non-neutralizing | n/a | 16.4 | Non-neutralizing | n/a |
| **58** | A | A2-3C08 | IGHV1-69 | IGKV3-20 | Trimer and monomer | S1/non-RBD | n.d. | Non-neutralizing | n/a | 18.5 | Non-neutralizing | n/a |
| **59** | A | A2-3C11 | IGHV3-11 | IGKV1-39 | Trimer and monomer | S1/non-RBD | n.d. | Non-neutralizing | n/a | 20.2 | Non-neutralizing | n/a |
| **60** | A | A1-1A11 | IGHV1-69 | IGKV3-20 | Trimer and monomer | S2 | n.d. | Non-neutralizing | n/a | 21.6 | Non-neutralizing | n/a |
| **61** | A | A2-1G08 | IGHV4-4 | IGKV1-39 | Trimer and monomer | S1/non-RBD | n.d. | Non-neutralizing | n/a | 22.2 | Non-neutralizing | n/a |
| **62** | A | A1-1A08 | IGHV1-69 | IGKV3-20 | Trimer and monomer | S1/non-RBD | n.d. | Non-neutralizing | n/a | 23.3 | Non-neutralizing | n/a |
| **63** | A | A2-2H04 | IGHV1-69 | IGKV3-20 | Trimer and monomer | S1/non-RBD | n.d. | Non-neutralizing | n/a | 23.6 | Non-neutralizing | n/a |
| **64** | A | A1-1G01 | IGHV3-23 | IGLV1-51 | Trimer and monomer | S1/non-RBD | n.d. | Non-neutralizing | n/a | 24.2 | Non-neutralizing | n/a |
| **65** | A | A1-1F01 | IGHV1-69 | IGKV3-20 | Trimer and monomer | S1/non-RBD | n.d. | Non-neutralizing | n/a | 24.5 | Non-neutralizing | n/a |
| **66** | B | B1-2C09 | IGHV4-39 | IGLV1-51 | Trimer and monomer | RBD | n.d. | Complete | 0.0385 | 99.9 | Non-neutralizing | n/a |
| **67** | B | B1-2E12 | IGHV3-21 | IGKV3-11 | Trimer and monomer | RBD | n.d. | Complete | 0.0571 | 100.0 | Neutralizer | 79.37 |
| **68** | B | B1-2D11 | IGHV3-21 | IGKV3-11 | Trimer and monomer | RBD | Ref-2b | Complete | 0.1121 | 100.0 | Neutralizer | 70.71 |
| **69** | B | B1-2A01 | IGHV1-46 | IGKV3-20 | Trimer and monomer | S2 | n.d. | Complete | 0.1310 | 99.0 | Neutralizer | 14.87 |
| **70** | B | B1-2B06 | IGHV1-69 | IGLV1-44 | Trimer and monomer | RBD | n.d. | Complete | 0.4232 | 97.0 | Non-neutralizing | n/a |
| **71** | B | B1-2F08 | IGHV1-69 | IGKV3-20 | Trimer and monomer | S2 | n.d. | Incomplete | 12.5660 | 67.8 | Non-neutralizing | n/a |
| **72** | B | B1-2C08 | IGHV3-23 | IGKV4-1 | Trimer only | RBD | n.d. | Incomplete | 16.6621 | 79.6 | Non-neutralizing | n/a |
| **73** | B | B1-2C03 | IGHV3-7 | IGKV3-20 | Monomer only | S2 | n.d. | Non-neutralizing | n/a | 16.5 | Non-neutralizing | n/a |
| **74** | B | B1-2B09 | IGHV4-61 | IGKV3-20 | Trimer only | Unresolved | n.d. | Non-neutralizing | n/a | 10.1 | Non-neutralizing | n/a |
| **75** | B | B1-2E09 | IGHV4-61 | IGKV3-20 | Trimer only | Unresolved | n.d. | Non-neutralizing | n/a | 25.7 | Non-neutralizing | n/a |
| **76** | B | B1-2D09 | IGHV4-61 | IGKV3-20 | Trimer only | S2 | n.d. | Non-neutralizing | n/a | 36.4 | Non-neutralizing | n/a |
| **77** | B | B1-1B08 | IGHV1-69 | IGKV3-20 | Trimer and monomer | S1/non-RBD | n.d. | Non-neutralizing | n/a | 0.0 | Non-neutralizing | n/a |
| **78** | B | B1-2C10 | IGHV1-69 | IGKV3-20 | Trimer and monomer | S1/non-RBD | 6.1 | Non-neutralizing | n/a | 6.4 | Non-neutralizing | n/a |
| **79** | B | B1-2E05 | IGHV1-69 | IGKV3-20 | Trimer and monomer | S1/non-RBD | 6.1 | Non-neutralizing | n/a | 7.4 | Non-neutralizing | n/a |
| **80** | B | B1-2C05 | IGHV1-69 | IGKV3-20 | Trimer and monomer | RBD | n.d. | Non-neutralizing | n/a | 31.4 | Non-neutralizing | n/a |
| **81** | C | C1-3A10 | IGHV1-69 | IGKV4-1 | Trimer and monomer | RBD | Ref-4 | Complete | 0.0023 | 100.0 | Neutralizer | 9.92 |
| **82** | C | C1-2E04 | IGHV1-69 | IGKV3-20 | Trimer and monomer | RBD | n.d. | Complete | 0.0235 | 99.3 | Non-neutralizing | n/a |
| **83** | C | C2-1B12 | IGHV2-5 | IGKV1-16 | Trimer and monomer | RBD | n.d. | Complete | 0.0334 | 99.0 | Non-neutralizing | n/a |
| **84** | C | C1-2C02 | IGHV1-69 | IGLV1-47 | Trimer and monomer | RBD | n.d. | Complete | 0.0365 | 99.9 | Non-neutralizing | n/a |
| **85** | C | C1-2E11 | IGHV1-69 | IGLV1-47 | Trimer and monomer | RBD | 4 | Complete | 0.0455 | 99.7 | Neutralizer | 25.00 |
| **86** | C | C1-1A12 | IGHV1-3 | IGKV2-30 | Trimer and monomer | S2 | n.d. | Complete | 0.0702 | 98.8 | Non-neutralizing | n/a |
| **87** | C | C1-2G08 | IGHV1-69 | IGLV1-47 | Trimer and monomer | RBD | n.d. | Complete | 0.0885 | 99.6 | Non-neutralizing | n/a |
| **88** | C | C2-1B01 | IGHV1-69 | IGLV1-47 | Trimer and monomer | RBD | n.d. | Complete | 0.1090 | 99.8 | Non-neutralizing | n/a |
| **89** | C | C1-2G07 | IGHV3-53 | IGKV3-15 | Trimer and monomer | RBD | n.d. | Complete | 0.1233 | 98.1 | Non-neutralizing | n/a |
| **90** | C | C1-1A03 | IGHV1-69 | IGLV1-40 | Trimer and monomer | RBD | n.d. | Complete | 0.1490 | 99.7 | Neutralizer | 70.71 |
| **91** | C | C1-2D06 | IGHV1-69 | IGKV1-5 | Trimer and monomer | RBD | n.d. | Complete | 0.2309 | 99.6 | Neutralizer | 50.00 |
| **92** | C | C1-2G04 | IGHV1-69 | IGKV1-5 | Trimer and monomer | RBD | n.d. | Complete | 0.4166 | 98.3 | Neutralizer | 31.50 |
| **93** | C | C1-2E02 | IGHV1-18 | IGKV4-1 | Trimer and monomer | RBD | Ref-2b | Complete | 1.0853 | 97.5 | Non-neutralizing | n/a |
| **94** | C | C1-2D04 | IGHV3-30 | IGKV3-15 | Trimer and monomer | RBD | n.d. | Incomplete | 0.7830 | 92.1 | Neutralizer | 63.00 |
| **95** | C | C1-2E09 | IGHV3-30-3 | IGKV3-15 | Trimer and monomer | RBD | n.d. | Incomplete | 1.0697 | 88.5 | Non-neutralizing | n/a |
| **96** | C | C1-2C12 | IGHV3-30 | IGKV3-15 | Trimer and monomer | RBD | n.d. | Incomplete | 1.2360 | 86.9 | Non-neutralizing | n/a |
| **97** | C | C1-2E06 | IGHV3-30 | IGKV3-15 | Trimer and monomer | RBD | Ref-2a | Incomplete | 1.4447 | 93.5 | Non-neutralizing | n/a |
| **98** | C | C1-2D11 | IGHV4-34 | IGKV3-11 | Trimer and monomer | S1/non-RBD | 1 | Incomplete | 2.4391 | 86.3 | Non-neutralizing | n/a |
| **99** | C | C1-2B09 | IGHV3-30 | IGKV3-15 | Trimer and monomer | RBD | n.d. | Incomplete | 4.8184 | 81.0 | Non-neutralizing | n/a |
| **100** | C | C2-1C05 | IGHV4-38-2 | IGLV1-51 | Trimer and monomer | RBD | n.d. | Incomplete | 25.1536 | 59.7 | Non-neutralizing | n/a |
| **101** | C | C1-2A05 | IGHV2-70 | IGLV1-44 | Trimer and monomer | S1/non-RBD | Ref-1 | Plateau | 0.0143 | 57.1 | Neutralizer | 1.97 |
| **102** | C | C1-2G11 | IGHV4-4 | IGLV1-40 | Trimer and monomer | S1/non-RBD | n.d. | Plateau | 0.0210 | 52.2 | Neutralizer | 12.50 |
| **103** | C | C1-2B12 | IGHV3-30 | IGKV4-1 | Monomer only | S1/non-RBD | n.d. | Non-neutralizing | n/a | 12.3 | Non-neutralizing | n/a |
| **104** | C | C1-2F03 | IGHV1-69 | IGKV1-39 | Monomer only | S2 | n.d. | Non-neutralizing | n/a | 25.9 | Non-neutralizing | n/a |
| **105** | C | C1-2C03 | IGHV4-59 | IGLV1-44 | Monomer only | S2 | n.d. | Non-neutralizing | n/a | 37.9 | Non-neutralizing | n/a |

**Table S2. Monoclonal antibodies, related to Figures 2, 3, 4, and 5.**

| # | Donor study ID | mAb name | Heavy chain V gene | Light chain V gene | Spike binding | Subdomain binding | Epitope cluster | Pseudovirus neutralization | Geometric mean IC50 (µg/mL) | Mean neutralization at 100 µg/mL | Authentic virus neutralization | Geometric mean IC100 (µg/mL) |
|---|---|---|---|---|---|---|---|---|---|---|---|---|
| **106** | C | C1-2A02 | IGHV4-59 | IGLV1-47 | Monomer only | S2 | n.d. | Non-neutralizing | n/a | 15.6 | Non-neutralizing | n/a |
| **107** | C | C1-3C09 | IGHV4-4 | IGLV1-40 | Trimer only | S2 | n.d. | Non-neutralizing | n/a | 0.0 | Non-neutralizing | n/a |
| **108** | C | C2-1C02 | IGHV1-69 | IGKV3-20 | Trimer and monomer | S1/non-RBD | n.d. | Non-neutralizing | n/a | 0.0 | Non-neutralizing | n/a |
| **109** | C | C2-1A10 | IGHV1-69 | IGKV3-20 | Trimer and monomer | S1/non-RBD | n.d. | Non-neutralizing | n/a | 0.0 | Non-neutralizing | n/a |
| **110** | C | C1-3B04 | IGHV1-69 | IGKV3-20 | Trimer and monomer | S1/non-RBD | n.d. | Non-neutralizing | n/a | 0.0 | Non-neutralizing | n/a |
| **111** | C | C1-2C10 | IGHV4-38-2 | IGLV1-51 | Trimer and monomer | RBD | n.d. | Non-neutralizing | n/a | 0.0 | Non-neutralizing | n/a |
| **112** | C | C1-2H05 | IGHV1-69 | IGKV3-20 | Trimer and monomer | S1/non-RBD | n.d. | Non-neutralizing | n/a | 0.0 | Non-neutralizing | n/a |
| **113** | C | C1-2D05 | IGHV1-69 | IGKV3-20 | Trimer and monomer | S1/non-RBD | 6.1 | Non-neutralizing | n/a | 0.0 | Non-neutralizing | n/a |
| **114** | C | C1-2A07 | IGHV1-69 | IGKV3-20 | Trimer and monomer | S1/non-RBD | 6.2 | Non-neutralizing | n/a | 0.0 | Non-neutralizing | n/a |
| **115** | C | C1-2E12 | IGHV1-69 | IGKV3-20 | Trimer and monomer | S1/non-RBD | 6.1 | Non-neutralizing | n/a | 0.0 | Non-neutralizing | n/a |
| **116** | C | C1-2B01 | IGHV1-69 | IGKV3-20 | Trimer and monomer | S1/non-RBD | n.d. | Non-neutralizing | n/a | 0.0 | Non-neutralizing | n/a |
| **117** | C | C1-3C12 | IGHV1-69 | IGKV3-20 | Trimer and monomer | S1/non-RBD | 6.3 | Non-neutralizing | n/a | 0.0 | Non-neutralizing | n/a |
| **118** | C | C1-3B06 | IGHV1-69 | IGKV3-20 | Trimer and monomer | S1/non-RBD | 6.3 | Non-neutralizing | n/a | 2.0 | Non-neutralizing | n/a |
| **119** | C | C1-2B07 | IGHV1-69 | IGKV3-20 | Trimer and monomer | S1/non-RBD | 6.1 | Non-neutralizing | n/a | 3.2 | Non-neutralizing | n/a |
| **120** | C | C1-1B07 | IGHV4-39 | IGKV3-15 | Trimer and monomer | S1/non-RBD | n.d. | Non-neutralizing | n/a | 3.6 | Neutralizer | 23.35 |
| **121** | C | C1-1A10 | IGHV1-69 | IGKV3-20 | Trimer and monomer | Unresolved | n.d. | Non-neutralizing | n/a | 6.3 | Non-neutralizing | n/a |
| **122** | C | C2-1A04 | IGHV1-69 | IGKV3-20 | Trimer and monomer | S1/non-RBD | 6.2 | Non-neutralizing | n/a | 9.0 | Non-neutralizing | n/a |
| **123** | C | C1-2D09 | IGHV4-39 | IGKV2D-30 | Trimer and monomer | RBD | n.d. | Non-neutralizing | n/a | 10.2 | Non-neutralizing | n/a |
| **124** | C | C2-1C01 | IGHV1-69 | IGKV3-20 | Trimer and monomer | S1/non-RBD | 6.2 | Non-neutralizing | n/a | 10.3 | Non-neutralizing | n/a |
| **125** | C | C1-3B09 | IGHV1-69 | IGKV3-20 | Trimer and monomer | S1/non-RBD | n.d. | Non-neutralizing | n/a | 13.8 | Non-neutralizing | n/a |
| **126** | C | C1-2H03 | IGHV1-69 | IGKV3-20 | Trimer and monomer | S1/non-RBD | 6.1 | Non-neutralizing | n/a | 14.8 | Non-neutralizing | n/a |
| **127** | C | C1-2C11 | IGHV4-4 | IGLV1-40 | Trimer and monomer | S1/non-RBD | n.d. | Non-neutralizing | n/a | 15.9 | Non-neutralizing | n/a |
| **128** | C | C1-2D12 | IGHV1-69 | IGKV3-20 | Trimer and monomer | S1/non-RBD | 6.3 | Non-neutralizing | n/a | 16.5 | Non-neutralizing | n/a |
| **129** | C | C1-3B07 | IGHV5-51 | IGKV1D-12 | Trimer and monomer | S1/non-RBD | n.d. | Non-neutralizing | n/a | 19.4 | Non-neutralizing | n/a |
| **130** | C | C1-2F12 | IGHV1-69 | IGKV3-20 | Trimer and monomer | S1/non-RBD | n.d. | Non-neutralizing | n/a | 19.6 | Non-neutralizing | n/a |
| **131** | C | C1-1B11 | IGHV4-39 | IGKV3-15 | Trimer and monomer | S1/non-RBD | 1 | Non-neutralizing | n/a | 19.9 | Non-neutralizing | n/a |
| **132** | C | C1-2H09 | IGHV1-69 | IGKV3-20 | Trimer and monomer | S1/non-RBD | n.d. | Non-neutralizing | n/a | 22.5 | Non-neutralizing | n/a |
| **133** | C | C1-2A10 | IGHV4-38-2 | IGLV1-51 | Trimer and monomer | RBD | n.d. | Non-neutralizing | n/a | 47.6 | Non-neutralizing | n/a |
| **134** | C | C1-2D03 | IGHV4-30-2 | IGLV2-23 | Trimer and monomer | S1/non-RBD | n.d. | Non-neutralizing | n/a | 52.1 | Non-neutralizing | n/a |
| **135** | C | C1-2C08 | IGHV4-30-2 | IGLV2-23 | Trimer and monomer | S1/non-RBD | n.d. | Non-neutralizing | n/a | 48.5 | Non-neutralizing | n/a |
| **136** | D | D2-1E05 | IGHV1-69 | IGKV3-20 | Trimer and monomer | RBD | n.d. | Complete | 0.0008 | 100.0 | Neutralizer | 0.50 |
| **137** | D | D1-1G01 | IGHV1-69 | IGKV3-20 | Trimer and monomer | RBD | Ref-4 | Complete | 0.0011 | 100.0 | Neutralizer | 2.96 |
| **138** | D | D1-1C04 | IGHV1-69 | IGKV3-20 | Trimer and monomer | RBD | n.d. | Complete | 0.0017 | 100.0 | Neutralizer | 0.50 |
| **139** | D | D1-1B07 | IGHV3-23 | IGKV1-5 | Trimer and monomer | RBD | Ref-4 | Complete | 0.0019 | 100.0 | Neutralizer | 0.64 |
| **140** | D | D2-1H06 | IGHV1-69 | IGKV3-20 | Trimer and monomer | RBD | n.d. | Complete | 0.0027 | 100.0 | Neutralizer | 0.60 |
| **141** | D | D1-1B09 | IGHV1-69 | IGKV1-17 | Trimer and monomer | RBD | Ref-4 | Complete | 0.0031 | 100.0 | Neutralizer | 2.20 |
| **142** | D | D1-1B10 | IGHV1-69 | IGKV3-20 | Trimer and monomer | RBD | n.d. | Complete | 0.0038 | 100.0 | Neutralizer | 0.15 |
| **143** | D | D2-1E01 | IGHV1-69 | IGKV3-20 | Trimer and monomer | RBD | Ref-4 | Complete | 0.0042 | 100.0 | Neutralizer | 1.97 |
| **144** | D | D2-1D11 | IGHV1-69 | IGKV3-20 | Trimer and monomer | RBD | Ref-4 | Complete | 0.0079 | 99.9 | Neutralizer | 0.30 |
| **145** | D | D1-1A08 | IGHV3-21 | IGLV1-51 | Trimer and monomer | RBD | n.d. | Complete | 0.0107 | 99.9 | Neutralizer | 1.00 |
| **146** | D | D2-1A01 | IGHV3-20 | IGKV4-1 | Trimer and monomer | RBD | n.d. | Complete | 0.0313 | 99.9 | Non-neutralizing | n/a |
| **147** | D | D1-1B02 | IGHV1-69 | IGKV2-28 | Trimer and monomer | RBD | Ref-5 | Complete | 0.0470 | 100.0 | Neutralizer | 19.84 |
| **148** | D | D1-1D07 | IGHV3-30 | IGKV3-15 | Trimer and monomer | RBD | Ref-2b | Complete | 1.3451 | 97.5 | Neutralizer | 63.28 |
| **149** | D | D2-2A08 | IGHV3-30 | IGKV3-15 | Trimer only | Unresolved | n.d. | Incomplete | 1.0847 | 92.5 | Non-neutralizing | n/a |
| **150** | D | D2-1F10 | IGHV3-30 | IGLV2-14 | Trimer and monomer | S1/non-RBD | n.d. | Plateau | 0.0367 | 62.7 | Non-neutralizing | n/a |
| **151** | D | D1-1F06 | IGHV1-69 | IGKV3-20 | Trimer and monomer | S1/non-RBD | 6.1 | Non-neutralizing | n/a | 46.1 | Non-neutralizing | n/a |
| **152** | D | D2-1A04 | IGHV1-69 | IGKV3-20 | Trimer and monomer | S1/non-RBD | n.d. | Non-neutralizing | n/a | 0.0 | Non-neutralizing | n/a |
| **153** | D | D1-1B05 | IGHV1-69 | IGKV3-20 | Trimer and monomer | S1/non-RBD | n.d. | Non-neutralizing | n/a | 0.0 | Non-neutralizing | n/a |
| **154** | D | D1-1D06 | IGHV3-21 | IGLV3-25 | Trimer and monomer | S1/non-RBD | 5 | Non-neutralizing | n/a | 9.1 | Non-neutralizing | n/a |
| **155** | D | D1-1E05 | IGHV1-69 | IGKV3-20 | Trimer and monomer | S1/non-RBD | 6.2 | Non-neutralizing | n/a | 14.2 | Non-neutralizing | n/a |
| **156** | D | D1-1F11 | IGHV4-39 | IGKV3-20 | Trimer and monomer | S1/non-RBD | 2 | Non-neutralizing | n/a | 14.3 | Non-neutralizing | n/a |
| **157** | D | D2-1D02 | IGHV1-69 | IGKV3-20 | Trimer and monomer | RBD | n.d. | Non-neutralizing | n/a | 17.6 | Non-neutralizing | n/a |
| **158** | D | D1-1B01 | IGHV4-39 | IGLV1-51 | Trimer and monomer | S1/non-RBD | n.d. | Non-neutralizing | n/a | 42.1 | Non-neutralizing | n/a |
| **159** | E | E1-1A03 | IGHV1-69 | IGKV1-33 | Trimer and monomer | RBD | Ref-4 | Complete | 0.0031 | 100.0 | Neutralizer | 0.62 |
| **160** | E | E1-2A02 | IGHV4-39 | IGLV1-51 | Trimer and monomer | RBD | n.d. | Complete | 0.0271 | 99.9 | Neutralizer | 0.79 |
| **161** | E | E1-2E01 | IGHV3-21 | IGLV1-44 | Trimer and monomer | RBD | Ref-2b | Complete | 0.0339 | 100.0 | Non-neutralizing | n/a |
| **162** | E | E1-2D06 | IGHV3-21 | IGLV1-44 | Trimer and monomer | RBD | n.d. | Complete | 0.0726 | 100.0 | Non-neutralizing | n/a |
| **163** | E | E1-2C07 | IGHV3-48 | IGKV1D-16 | Trimer only | RBD | Ref-4 | Complete | 0.1125 | 99.9 | Neutralizer | 2.21 |
| **164** | E | E2-1A05 | IGHV3-11 | IGKV1-39 | Trimer and monomer | RBD | n.d. | Complete | 0.1757 | 99.6 | Non-neutralizing | n/a |
| **165** | E | E1-2E05 | IGHV1-69 | IGKV1-12 | Trimer only | RBD | n.d. | Incomplete | 0.6370 | 94.3 | Neutralizer | 7.14 |
| **166** | E | E1-2E02 | IGHV3-49 | IGKV1-16 | Trimer and monomer | RBD | n.d. | Incomplete | 1.3939 | 92.1 | Non-neutralizing | n/a |
| **167** | E | E1-2A05 | IGHV3-23 | IGLV1-51 | Trimer and monomer | RBD | n.d. | Incomplete | 21.5304 | 68.3 | Non-neutralizing | n/a |
| **168** | E | E1-2E08 | IGHV3-74 | IGKV3D-7 | Trimer and monomer | S1/non-RBD | Ref-1 | Plateau | 0.0045 | 75.0 | Non-neutralizing | n/a |
| **169** | E | E1-2B05 | IGHV3-74 | IGKV3D-7 | Trimer and monomer | S1/non-RBD | n.d. | Plateau | 0.0057 | 70.8 | Non-neutralizing | n/a |
| **170** | E | E1-2E04 | IGHV3-74 | IGKV3D-7 | Trimer and monomer | S1/non-RBD | Ref-1 | Plateau | 0.0093 | 77.2 | Non-neutralizing | n/a |
| **171** | E | E1-2A10 | IGHV3-49 | IGLV1-40 | Trimer and monomer | S1/non-RBD | n.d. | Non-neutralizing | n/a | 0.0 | Non-neutralizing | n/a |
| **172** | E | E1-2D07 | IGHV1-69 | IGKV3-20 | Trimer and monomer | S1/non-RBD | n.d. | Non-neutralizing | n/a | 0.0 | Non-neutralizing | n/a |
| **173** | E | E1-2D03 | IGHV3-49 | IGLV1-40 | Trimer and monomer | S1/non-RBD | n.d. | Non-neutralizing | n/a | 0.0 | Non-neutralizing | n/a |
| **174** | E | E1-2B03 | IGHV3-21 | IGKV1-13 | Trimer and monomer | S1/non-RBD | n.d. | Non-neutralizing | n/a | 0.0 | Non-neutralizing | n/a |
| **175** | E | E1-2C04 | IGHV3-49 | IGLV1-40 | Trimer and monomer | S1/non-RBD | 6.1 | Non-neutralizing | n/a | 0.0 | Non-neutralizing | n/a |
| **176** | E | E2-1A10 | IGHV4-4 | IGKV3-11 | Trimer and monomer | S1/non-RBD | 2 | Non-neutralizing | n/a | 15.7 | Non-neutralizing | n/a |
| **177** | E | E1-2C06 | IGHV3-21 | IGLV2-14 | Trimer and monomer | S1/non-RBD | n.d. | Non-neutralizing | n/a | 28.1 | Non-neutralizing | n/a |
| **R1** | Reference | REGN3051 | IGHV3-23 | IGKV1-5 | Trimer and monomer | RBD | n/a | Complete | 0.0025 | 100.0 | Neutralizer | 1.42 |
| **R2** | Reference | LCA60 | IGHV3-15 | IGLV2-23 | Trimer and monomer | RBD | n/a | Complete | 0.0106 | 100.0 | Neutralizer | 8.62 |
| **R3** | Reference | m336 | IGHV1-69 | IGKV1-17 | Trimer and monomer | RBD | n/a | Complete | 0.0212 | 100.0 | Neutralizer | 2.15 |
| **R4** | Reference | D12 | IGHV3-21 | IGKV1-39 | Trimer and monomer | RBD | n/a | Complete | 0.0158 | 99.9 | Neutralizer | 7.98 |
| **R5** | Reference | MERS-GD27 | IGHV1-69 | IGLV1-40 | Trimer only | RBD | n/a | Complete | 0.8087 | 99.3 | Neutralizer | 3.03 |
| **R6** | Reference | MCA1 | IGHV1-69 | IGKV3-20 | Trimer and monomer | RBD | n/a | Complete | 0.9580 | 99.7 | Neutralizer | 5.15 |
| **R7** | Reference | G2 | IGHV1-3 | IGKV4-1 | Trimer and monomer | S1/non-RBD | n/a | Plateau | 0.0064 | 74.6 | Neutralizer | 26.46 |

n.d., not determined; n/a, not applicable

* For antibody C1-2D03, only one replicate reached >50% neutralization. According to the predefined criterion requiring >50% neutralization in both replicates, the antibody was classified as non-neutralizing.

**Supplemental Table 3. Cryo-EM data collection and refinement statistics, related to Figure 4.**

| **Sample** | MERS S-2P + A1-1F12 | | MERS S-2P + C1-2E11 | | MERS S-2P + E1-1A03 | | MERS S1 + C1-2B07 + αCH1 nanobody + Legobody Fab | |
|---|---|---|---|---|---|---|---|---|
| EMDB | EMD-XXXX | | EMD-XXXXX | | EMD-XXXXX | | EMD-XXXXX | |
| PDB ID | XXXX | | XXXX | | XXXX | | XXXX | |
| **EM data collection** | | | | | | | | |
| Microscope | FEI Titan Krios | | | | | | FEI Glacios | |
| Voltage (kV) | 300 | | | | | | 200 | |
| Detector | Gatan K3 | | | | | | Falcon IV | |
| Energy filter | Gatan BioContinuum | | | | | | None | |
| Slit width (eV) | 20 | | | | | | N/A | |
| Magnification (nominal) | 105,000 | | | | | | 70,000 | |
| Pixel size (Å/pixel) | 0.8332 | | | | | | 0.94 | |
| Frames per exposure | 100 | | | | | | 60 | |
| Exposure ($e^-/Å^2$) | 80 | | | | | | 49 | |
| Defocus range (µm) | 1.5–2.5 | | | | | | 1.5–2.5 | |
| Tilt angle (°) | 0 | | | | | | 30 | |
| Micrographs collected | 5,265 | | 2,692 | | 5,049 | | 1,827 | |
| Micrographs accepted | 4,015 | | 2,447 | | 4,383 | | 1,595 | |
| Particles (initial) | 1,693,336 | | 1,117,338 | | 3,125,803 | | 2,932,415 | |
| Automation software | SerialEM | | | | | | | |
| **3D reconstruction statistics** | *Global* | *Local* | *Global* | *Local* | *Global* | *Local* | *Global* | *Local* |
| Particles (final) | 745,657 | | 124,207 | | 81,455 | | 618,726 | |
| Symmetry | C1 | C1 | C1 | C1 | C3† | C1 | C1 | C1 |
| Map sharpening B factor ($Å^2$) | -83.6 | -92.3 | -73.2 | -83.7 | -58.8 | -66.5 | -157.4 | -136.5 |
| Unmasked resolution at 0.5 FSC (Å) | 3.7 | 4.5 | 7.9 | 9.0 | 9.3 | 12.6 | 4.3 | 4.6 |
| Masked resolution at 0.5 FSC (Å) | 3.0 | 3.4 | 3.8 | 4.0 | 4.0 | 4.2 | 4.0 | 3.7 |
| Unmasked resolution at 0.143 FSC (Å) | 3.2 | 3.8 | 4.1 | 5.3 | 6.5 | 8.2 | 3.9 | 4.0 |
| Masked resolution at 0.143 FSC (Å) | 2.7 | 3.0 | 3.3 | 3.5 | 3.5 | 3.6 | 3.5 | 3.3 |
| **Model refinement and validation statistics** | | | | | | | | |
| Refinement package | Phenix 1.21 | | | | | | | |
| Composition | | | | | | | | |
| Protein residues | 439 | | 430 | | 438 | | 567 | |
| NAG/MAN/BMA | 1/0/0 | | 1/0/0 | | 0/0/0 | | 8/1/2 | |
| Bond length RMSD (Å) | 0.003 | | 0.003 | | 0.004 | | 0.003 | |
| Bond angle RMSD (°) | 0.705 | | 0.630 | | 0.720 | | 0.662 | |
| Average B factors ($Å^2$) | | | | | | | | |
| Amino acids | 91.79 | | 57.36 | | 57.24 | | 76.05 | |
| Ligands | 30 | | 66.20 | | N/A | | 96.77 | |
| Ramachandran | | | | | | | | |
| Favored (%) | 96.06 | | 95.00 | | 96.74 | | 95.37 | |
| Allowed (%) | 3.94 | | 5.00 | | 3.26 | | 4.63 | |
| Outliers (%) | 0 | | 0 | | 0 | | 0 | |
| Rotamer outliers (%) | 0 | | 0.81 | | 0 | | 0 | |
| Clashscore | 3.73 | | 4.34 | | 2.40 | | 4.16 | |
| Cβ outliers (%) | 0 | | 0 | | 0 | | 0 | |
| CaBLAM outliers (%) | 1.65 | | 3.17 | | 1.42 | | 1.80 | |
| CC (mask) | 0.73 | | 0.73 | | 0.70 | | 0.66 | |

† Reconstructed with C3 symmetry relaxation.
